# Molecular profiling of the naked mole-rat hypothalamus reveals a developmental basis for noncanonical sex differentiation

**DOI:** 10.64898/2026.12.15.773965

**Authors:** Elizabeth Chamiec-Case, Dustin J. Sokolowski, Melissa M. Holmes, Michael D. Wilson, Thomas J. Park, Rochelle Buffenstein, Eran A. Mukamel, Dhananjay Bambah-Mukku

## Abstract

Naked mole-rats (NMRs) exhibit a rare and extreme form of social organization known as eusociality, providing an opportunity to uncover mechanisms underlying evolutionary innovations in the neural control of mammalian reproduction and behavior. Unlike other mammals, NMRs do not display sex differences in external morphology or behavior often well into adulthood, indicating that reproductive neoteny is a defining feature of their social organization. Past research has identified behavioral and chemical signals driving the maintenance of social hierarchies in NMR colonies, but the mechanisms underlying the developmental delay in reproductive maturation remain poorly understood. Here we used single nucleus RNA sequencing of the NMR hypothalamus to compare cell type-specific gene expression across sex, reproductive status, and species. Our analysis uncovered broadly conserved hypothalamic cell types compared to mice, including largely conserved marker gene expression with a few notable exceptions. We identified species-specific molecular differences within orthologous cell types as well as novel subpopulations, which may confer functional innovations in physiology and behavior. Strikingly, we find that cell type-specific sex differences significantly emerge following the transition to breeder status in adulthood. We further discovered that early postnatal gene expression is largely sexually monomorphic in NMRs, despite the expression of the receptors and enzymes required to generate neonatally masculinized gene expression profiles as in other rodents. We suggest that reproductive neoteny in NMRs is driven by the absence of the male-specific perinatal testosterone surge that is thought to be canonical in mammals. Our findings indicate that eusociality in NMRs is enabled by the loss of a systemic developmental hormonal signal, providing further evidence of peripheral innovations driving the evolution of novel social traits.

## INTRODUCTION

Naked mole-rats (*Heterocephalus glaber*) exhibit a wide array of behavioral and physiological departures from other eutherian mammals, including noncanonical thermoregulation, high pain thresholds, resistance to cancer, hypoxia tolerance, extended lifespans and a eusocial colony organization reminiscent of many arthropods^1–8^. Eusociality is an extreme social organization defined by cohabitation of overlapping generations, cooperative care of offspring, and an extreme reproductive division of labor^1,9^. NMRs live in large colonies consisting of a single reproductive “queen”, typically one breeding male, and reproductively suppressed subordinates of both sexes^1^. Unlike chromosomally-determined caste differentiation in many eusocial arthropods, reproductive suppression in NMRs is socially mediated and reversible^10^. Social and chemical signals from queens suppress the pubertal transition in subordinates, which can be rapidly induced in the absence of a queen^11,12^. Subordinate NMRs do not show sex differences in external genitalia, gross brain anatomy, or behavior well into their decades-long lifespan, indicating a prolonged juvenility or reproductive neoteny^13–22^. We hypothesize that reproductive neoteny represents a permissive landscape for the maintenance of a strict reproductive division of labor. However, the mechanisms underlying reproductive neoteny and the suppression of behavioral and morphological sex differences in NMRs remain unknown.

In all mammals studied thus far, sex differentiation of the brain and behavior occurs via a two-phase process driven by sex hormone release in the perinatal and pubertal stages^23,24^. A male-specific perinatal surge of testosterone masculinizes gene expression and neuronal numbers in brain regions such as the hypothalamus and extended amygdala, both directly and through its conversion to estradiol by aromatase^25–27^. Later, during the pubertal transition, circulating hormones are thought to activate latent circuits that control sex-specific behaviors such as mating and aggression. Perinatal injections of estradiol or testosterone in female mouse pups are sufficient to masculinize gene expression, neuronal numbers, and adult behavior, underscoring the importance of early-life sex-hormone exposure in sculpting circuits for adult social behaviors^25,28,29^.

The hypothalamus controls many aspects of physiology and behavior that differ in NMRs, including thermoregulation, thirst, social behavior, energy metabolism, and reproductive maturation^30–40^. Molecular, anatomical, and single-cell RNA sequencing (scRNA-seq) studies in mice have identified hypothalamic cell types controlling distinct behaviors, homeostatic functions, and reproduction^38,39,41–49^. Moreover, several sexually dimorphic hypothalamic cell types have been causally linked to sex differences in behavior and physiology^37,50,51^. In the NMR, oxytocin neuron number is elevated in subordinates, and sex-specific elevation of *Ar*, *Esr1*, *Pgr, Cyp19a1* has been reported in bulk hypothalamus RNAseq data, indicating that the hypothalamus has both conserved core functionality and adaptive cellular programs^52,53^. These findings position the hypothalamus as a potential hub for the evolutionary diversification of function through shifts in gene expression within functionally conserved cell types.

To obtain mechanistic insights into NMR innovations in physiology, behavior and reproduction, we performed snRNA-seq of the NMR hypothalamus across reproductive statuses and sexes and compared cellular resolution transcriptomes with those of mice. Our dataset includes 413,206 high-quality single cell profiles from 20 individual animals (pooled into 9 biological replicates). First, we discovered largely conserved cell type identity with some key differences in marker gene expression strongly indicative of functional divergence. Second, we report exemplars of four distinct modes of cell type divergence, including novel subpopulations that have not been reported in other mammals. Third, we identify status-specific gene expression differences, which point to both overlapping and distinct mechanisms for reproductive status transition in males and females. Finally, we find that NMRs display very few cell type-specific sex differences in gene expression from birth into adult subordinates (9 months to 2 years) and that large scale transcriptomic sex differences emerge only following transition to the breeder state. We suggest that reproductive neoteny in NMRs was enabled by a loss of the canonical perinatal sex hormone surge, providing a model in which social status, and not perinatal development, drives sex differences in gene expression, morphology, and behavior.

## RESULTS

### Conservation of hypothalamic cell-types in NMRs

To create a cellular census of the adult NMR hypothalamus, we performed snRNA-seq on hypothalami of adult breeder (queen and breeder male) and adult subordinate male and female NMRs (3-4 samples per sex and status) (Fig. 1A, Table S1). Hypothalami were collected from the anterior boundary of the Median Preoptic Nucleus (MnPO), based on the shape of the anterior commissure, to the posterior boundary of the mammillary body, based on the shape of the mammillary body. Adjacent, non-hypothalamic regions (with the exception of the Bed Nucleus of the Stria Terminalis (BNST)) were excluded from analysis based on the expression of marker genes (e.g. Ventral Tegmental Area (VTA) cells were distinct from hypothalamic cells on a UMAP and expressed high levels of *Slc17a7*, *Th*, and *Slc6a3*). After filtering with quality control metrics, we obtained transcriptional profiles from 134,593 nuclei from 6 (3 queens, 3 breeding males) adult breeders and 278,613 from 14 adult subordinates (pooled into 6 samples) (Table S3). Within each status, marker gene expression was used to divide nuclei into neuronal and non-neuronal classes (Table S2). We observed nuclei that matched the marker gene profile of all broad cell types (excitatory neurons, inhibitory neurons, astrocytes, microglia, macrophages, endothelial cells, fibroblasts, oligodendrocyte progenitor cells, mature oligodendrocytes, tanycytes, and pericytes), suggesting conservation of broad brain cell types (Fig. 1B, Fig. S17).

**Figure 1:**
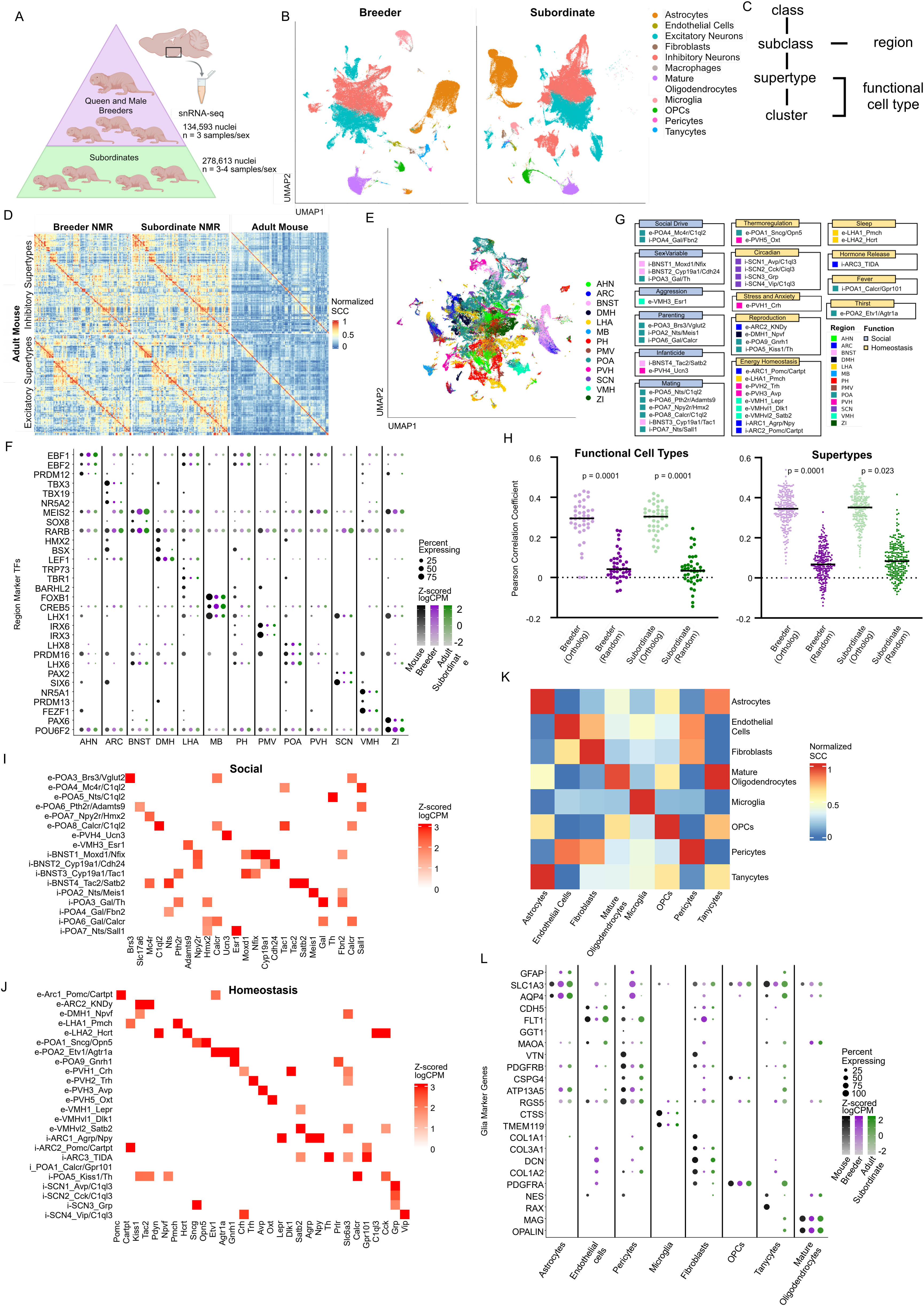
snRNA-seq of the naked mole-rat hypothalamus reveals cellular conservation with murine hypothalamus. A) Experimental design for snRNA-seq of NMR hypothalamus across sex and status. B) UMAP of major neuronal and glial cell types in breeder (left) and adult subordinate (right) datasets. C) Schematic of hierarchical label transfer from Allen Brain Cell Atlas (ABC Atlas) and definition of regions and functionally annotated cell types. D) Pairwise normalized spearman correlation coefficients between adult mouse ABC atlas supertypes with breeder NMR, subordinate NMR, and autocorrelation. E) UMAP of all NMR neurons colored by region of origin. F) Transcription factor (TF) markers of each NMR region visualized in mouse (black), breeder NMR (purple), and subordinate NMR (green). G) Functionally annotated cell types previously described in murine literature, organized by social or homeostatic function. H) Pearson correlation coefficients between breeder (purple) or adult subordinate (green) NMR and mouse orthologous (light color) or randomly paired (dark color) cell types using intersecting highly variable genes (HVG); paired t-test. I) Z-scored CPM of canonical marker genes in social functionally annotated cell type (breeders and subordinates combined) where z-scores > 1 (indicating enrichment) are displayed. J) Z-scored CPM of canonical marker genes in homeostatic functionally annotated cell type (breeders and subordinates combined) where z-scores > 1 (indicating enrichment) are displayed. K) Pairwise normalized spearman correlation coefficients between NMR (breeder and adult subordinate combined) and mouse versus mouse glial types. L) Canonical marker genes of glia cell types in mouse (black), breeder NMR (purple), and adult subordinate NMR (green).

Previous studies have demonstrated remarkable conservation of hypothalamic cell types between evolutionarily distant mammalian species, which led us to reason that label transfer from mouse reference data would allow us to classify a majority of NMR cell types^68–70^. To classify neuronal populations, we performed hierarchical label transfer within excitatory and inhibitory neurons using the Allen Brain Cell (ABC) atlas as reference data to assign class, subclass, supertype, and cluster classifications to each NMR nucleus (Fig. 1C). Out of the 269 ABC murine supertypes, we identified NMR orthologs for 237 (88%) in breeders and 240 (89%) in adult subordinates (Table S4). Murine supertypes without NMR orthologs may be due to dropout of small cell types, differences in dissection region, and/or cell types that are not conserved between mice and NMRs. All of the supertypes absent from both breeder and adult subordinate NMRs are annotated with one hypothalamic subregion and one non-hypothalamic subregion (such as central amygdala-BNST, medial amygdala-BNST, ventral lateral geniculate-ZI) or the mamillary nucleus, giving us high confidence that these cell types are absent due to dissection boundaries. Our label transfer method identified conserved and mouse-specific cell types but cannot identify NMR-specific supertypes.

Pairwise spearman correlation coefficients (SCCs) on intersecting highly variable genes between mouse and NMR supertypes revealed high transcriptional similarity specific to orthologous supertypes across species (raw SCC values 0-0.54, median of 0.35, between orthologous supertypes, Fig. 1D). Supertype “0571 VMH Nr5a1 Glut_6” in breeders had the lowest SCC value of 0, indicating high transcriptional divergence. Excitatory and inhibitory neurons had similar median SCCs between orthologous cell types (0.35 in excitatory, 0.34 in inhibitory). To spatially contextualize the NMR hypothalamus, we categorized subclasses into regions defined in the Allen Institute CCF atlas^71^ (Table S5) and found that nuclei organized in UMAP space according to predicted regional identity (Fig. 1E, Fig S19-20). Together, these data indicate high conservation of hypothalamic neuronal architecture between mice and NMRs, further substantiating recent studies showing cellular-resolution evolutionary conservation of the hypothalamus^68,72–75^. Moreover, we observed cross-species concordance of hypothalamic region-specific transcription factor expression, pointing to broad similarity in developmental specification of hypothalamic regions in mice and NMRs (Fig. 1F).

To further explore the molecular and functional conservation of NMR hypothalamic cell types, we next defined a subset of cell types that have been molecularly defined and functionally characterized in laboratory mice as being involved in social or homeostatic functions, which we name “functionally annotated cell types” throughout the manuscript (Fig. 1G).

To define functionally annotated cell types in the ABC mouse atlas, we used a combination of canonical marker gene expression and label transfer. For label transfer, we used data from the study in which each cell type was originally identified as the reference, the ABC atlas as the query, and the same methods as described above. The ABC supertypes and clusters that best aligned with the previously defined cell types by marker gene expression and transcriptional profile were grouped to denote functionally annotated cell types (Table S7). In the NMR datasets, functionally annotated cell types were labeled based on the supertypes and clusters identified in the ABC dataset (Fig. 1C). Since marker gene expression can differ between species, broad transcriptional profile through label transfer, and not marker gene expression, were used to identify functionally annotated cell types in NMRs.

We adopted a nomenclature for functionally annotated cell types that denotes the neurotransmitter identity of the cell type, the murine hypothalamic region, and the canonical murine marker genes. Our label transfer approach identified NMR counterparts to every murine hypothalamic functionally annotated cell type (Fig. S21-23). To quantify the transcriptional profiles of these cell types across species, we calculated Pearson correlation coefficients (PCC) between orthologous (light color) or randomly paired (dark color) functionally annotated cell types or supertypes in both breeder (purple) and subordinate (green) statuses (Fig. 1H). In both adult breeders and subordinate NMRs, orthologous cell types exhibited significantly higher PCCs than random pairings (paired t-test, FDR < 0.05) at all levels of clustering, demonstrating highly specific molecular conservation of social- and homeostasis-implicated cell types.

To assess the cross-species conservation of canonical molecular markers for each functionally annotated cell type, we examined the expression of marker genes (Fig. 1I-J, Fig. S24). Notably, many NMR cell types express murine canonical markers within orthologous cell types. For example, cell types of the Paraventricular Nucleus (PVH), including *Oxt*, *Avp*, *Trh*, *Crh*, and *Ucn3*-marked populations^44^, as well as those involved in important homeostatic functions, including the Arcuate nucleus (Arc) *Agrp neurons* involved in hunger^76^, MnPO *Etv1*/*Agtr1a*-marked neurons controlling thirst^77,47^, and lateral hypothalamus (LHA) *Hcrt* neurons involved in sleep-wake regulation^78^. Conversely, we also identified some orthologous populations that lack enriched expression of one or more marker genes compared to their murine counterparts. Interestingly, many of these cell types reside in the Preoptic Area (POA) and have been implicated in social or reproductive functions in mice^36,43,54^. Together, these data indicate a high degree of conservation of hypothalamic neuronal cell types with some important species-specific variation within cardinal marker genes.

We next examined the organization and conservation of non-neuronal orthologous cell-types (Fig. S17). Pairwise SCC analysis between non-neuronal cell classes from NMRs and mice revealed that astrocytes, mature oligodendrocytes, microglia, and oligodendrocyte progenitor cells (OPCs) were most similar to their mouse orthologs across sexes and reproductive status (Fig. 1K). In contrast, NMR tanycytes exhibited greatest similarity to mouse astrocytes and mature oligodendrocytes with substantially lower correlation with mouse tanycytes. Marker gene expression of non-neuronal cell types is highly conserved across species and NMR statuses (Fig. 1L). Of note, NMR tanycytes show a loss of expression of *Rax*, the canonical marker for tanycytes, but retain the expression of *Nes* as well as tanycyte subclass markers, including *Frzb*, *Dio2*, *Crym*, *Cd59a*, *Vcan*, *Col25a1*, and *Cacna2d2*^79^. *Rax* plays a critical role in the developing retina, and NMRs have severely impaired vision, suggesting our inability to detect *Rax* may be driven by protein relaxation or a regulatory loss^80,81^. *Rax* protein relaxation is unlikely as the octapeptide, homeobox, and “Otp, Aristaless, and Rax” domains are identical between mouse, human, NMR, and *Bathyergus suillus*, a solitary short lived, and vision impaired African mole-rat (Fig S30. However, we see a putative decrease in gene expression across several bulk tissues in the NMR compared to all tanycyte submarkers other than *Dio2*, including the NMR hypothalamus. These findings suggest that *Rax* is under the limit of detection in our assay due to relaxed regulatory machinery in *Rax* (Fig S30). In alignment with Fig. 1K, NMR putative tanycytes also express high levels of markers of astrocytes (*Slc1a3*, *Aqp4*, and *Gfap*) and mature oligodendrocytes (*Mag* and *Opalin*) (Fig. 1H). These data indicate that non-neuronal cell types are highly conserved in the NMR, with the exception of putative tanycytes, which show species-specific gain and loss of marker gene expression.

In summary, we observe remarkable conservation of hypothalamic cell-type organization in mice and NMRs. In fact, we see that there exist more orthologous cell types between mice and NMRs (89%) than humans (78%)^82^. This lends support to the notion that species-specific phenotypes might arise through modulation of orthologous cell types that drive behavioral and physiological differences.

### Species-specific cell type differences

Having established broad conservation of hypothalamic cellular composition between mice and NMRs, we next aimed to identify major molecular differences within conserved cell types that might drive species-specific behaviors and physiology. We conceptualize these differences into four non-mutually exclusive models: 1) the loss of expression of a functionally relevant marker gene in specific cell-types, thereby disrupting neurotransmitter or neuromodulator identity; 2) the division of a cell type into novel subpopulations, which may have distinct specialized functions; 3) the loss of a functionally important gene across multiple cell types, either by changes in cis-regulation or pseudogenization; and 4) the species-specific gain of expression of a gene that may confer novel organismal physiology or behavior (Fig. 2A). To explore these models in the context of social and homeostatic functions, we focused our analysis on putative functionally annotated cell types as well as unique physiological innovations in NMRs.

**Figure 2:**
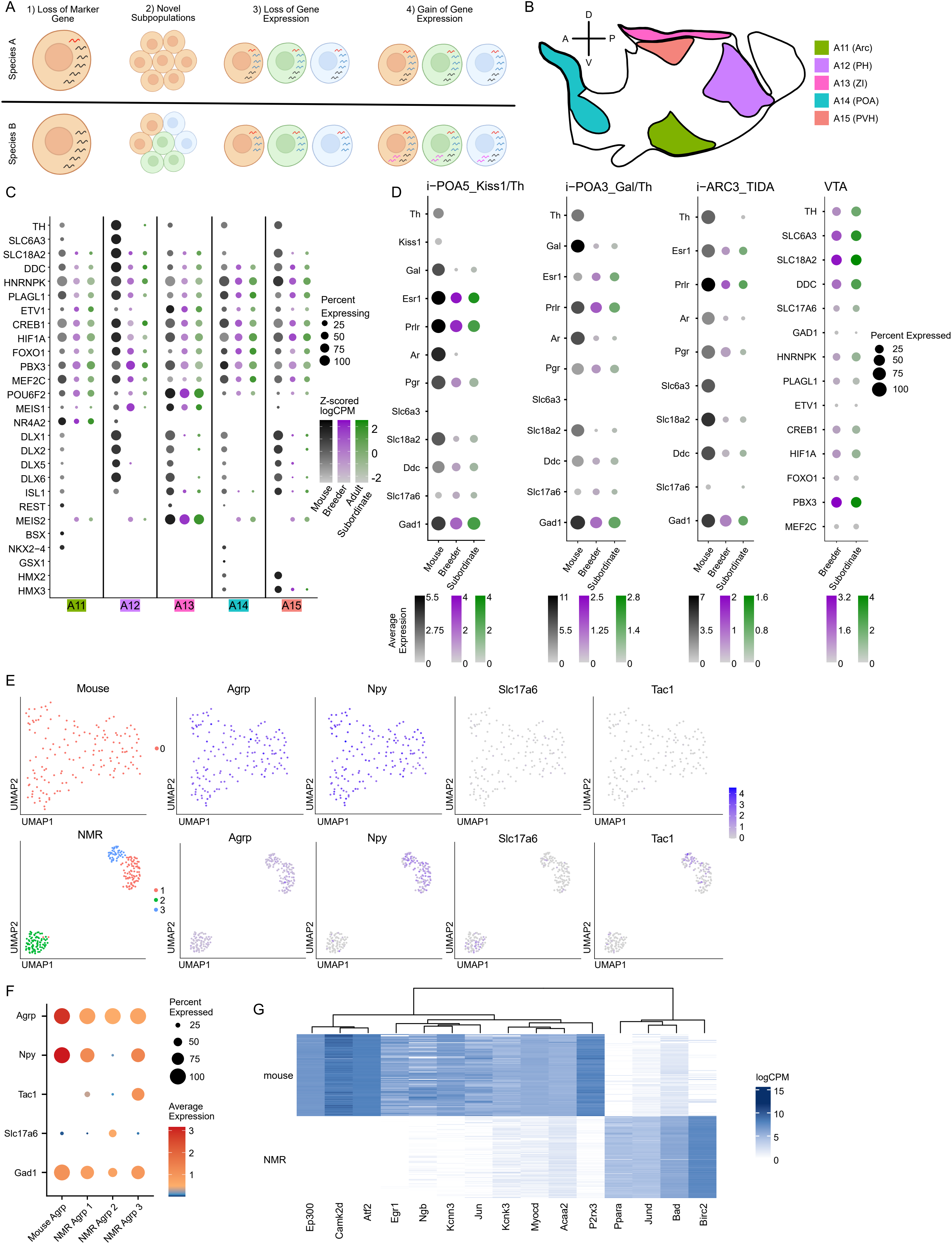
Models of molecular divergence of NMR cell types. A) Cartoon depicting models of cell type divergence from mouse reference cell types. B) Schematic depicting localization of anatomically defined dopaminergic populations. C) Expression of dopamine synthesis and transport genes and transcription factors regulating dopamine production in each anatomical dopamine population in mouse (black), breeder NMR (purple), and adult subordinate NMR (green). D) Expression of cell type markers and dopamine synthesis and transport genes in *Th*-marked functionally annotated cell types in mice (black) and their orthologs in NMR subordinates (green) and breeders (purple). E) UMAPs of subclusters and feature plots of *Agrp*, *Npy*, *Slc17a6*, and *Tac1* in mouse (top) and NMR (bottom, breeder and adult subordinate combined) *Agrp*-expressing cells. F) logCPM expression of NMR *Agrp* subpopulation markers in mouse and NMR. G) logCPM expression of NMR-biased and mouse-biased hypoxia related genes across supertypes in mouse and NMR.

#### Loss of a marker gene within a conserved cell type

Tyrosine hydroxylase, encoded by gene *Th*, is the rate limiting enzyme in the biosynthesis of catecholamines, including dopamine and norepinephrine. Several anatomically distinct subsets of dopaminergic neurons have been identified in the rodent midbrain as well as populations within the hypothalamus, traditionally labeled as A11-15 (Fig. 2B)^83^. In the hypothalamic dopaminergic populations A11-15, NMRs have a marked reduction of *Th*-expressing neurons. The level of expression of *Th* in *Th*+ A11-15 cells is consistent across species and statuses (logCPM minimum 3.38-4.05, median 6.40-6.47, maximum 9.13-10.2). However, the percent of A11-A15 cells expressing nonzero levels of *Th* ranges from 20-99% in mice (ABC Atlas) but is only 0.08%-4% in breeders NMRs and 0.3-5.7% in adult subordinate NMRs. In NMRs, the reduction of *Th*-expressing neurons occurs without gross alterations in the presence of other genes involved in dopamine synthesis and signaling, including DOPA decarboxylase (*Ddc*), dopamine transporter (*Slc6a3*), and vesicular monoamine transporter 2 *(Slc18a2*) (Fig. 2C). This loss of *Th* expression was specific to hypothalamic populations, as we observed strong expression of *Th* in single nucleus analysis of VTA dopaminergic neurons which were included in our anatomical dissection due to their proximity to the hypothalamus and removed from further analysis (Fig. 2D, S25).

Prior studies have described distinct transcription factors controlling the expression of Th in the midbrain and hypothalamic cell types, leading us to reason that loss of *Th* expression in the hypothalamus might arise from the loss of region-specific transcription factor expression and/or changes in cis-regulatory elements^84^. We found conserved expression of many transcription factors known to regulate murine *Th* expression in NMRs, including *Hnrnpk*, *Nr4a2*, *Etv1*, *Creb1*, *Hif1a*, *Foxo1, Nr4a2, Meis1, Meis2, Pou6f2, and Hmx3*^85^. By contrast, the NMR A11-A15 populations NMR had no expression of Dlx family factors (*Dlx1, Dlx2, Dlx5,* and *Dlx6*) and some region-specific transcription factors (*Rest, Bsx, Nkx2-4, Gsx1,* and *Hmx2*). This indicates that the mechanisms underlying the hypothalamic loss of *Th* expression are likely linked to cis-regulatory elements or governed by region- or family-specific transcription factor expression.

Three functionally important *Th*-expressing cell types within the hypothalamus are likely to be involved in social behavior regulation in NMRs: i-ARC3_TIDA, i-POA5_Kiss1/Th, and i-POA3_Gal/Th (Fig. 2D)^12,37,43^. The arcuate i-ARC3_TIDA neurons, which play an important role in the regulation of prolactin release from the pituitary, have nonzero but highly reduced *Th-*expressing neurons in adult subordinates compared to mice. These cells also have a loss of *Slc6a3* expression, indicating a potential difference in the regulation of dopamine release and reuptake in NMR TIDA neurons. The i-POA5_Kiss1/Th and i-POA3_Gal/Th populations have a complete loss of *Th-*expressing neurons but conservation of other dopamine-related genes (Fig. 2D).

Together, these findings identify hypothalamus-specific loss of *Th* neurons as an example of molecular divergence within orthologous cell types. Given the requirement of *Th* for dopamine synthesis, this divergence may alter dopaminergic signaling with significant functional consequences in NMRs.

#### Emergence of NMR-specific novel subpopulations

Agouti-related peptide (*Agrp*) and Neuropeptide Y (*Npy*) co-expressing inhibitory neurons of the arcuate nucleus have been extensively studied in mice for their role in feeding, energy balance and metabolism^33,86,87^. Subclustering of NMR neurons expressing *Agrp* above a threshold (logCPM > 0.25) revealed three transcriptionally distinct populations; one subcluster closely resembles the canonical murine *Agrp/Npy* population whereas the remaining two subclusters represent candidate NMR-specific cell types (Fig. 2E). NMR Agrp 1 is the murine ortholog, expressing *Agrp, Npy,* and *Gad1*, while NMR Agrp 2 and NMR Agrp 3 appear to be species-specific novel subpopulations. NMR AGRP 2 coexpresses *Gad1* and the glutamate transporter 2 (*Slc17a6*) but not *Npy*, suggesting the ability to release both glutamate and GABA. NMR AGRP 3 expresses *Agrp, Npy,* and *Gad1* as well as *Tac1*, which is not expressed in murine Agrp neurons (Fig. 2F). Interestingly, despite the novel expression of *Tac1*, all of the NMR AGRP 3 cells fall into the i-ARC1_Agrp/Npy cell type by label transfer. Thus, we believe that NMR *Agrp*-expressing neurons exemplify a second mechanism of molecular innovation, in which the emergence of novel subpopulations may diversify the functionality of an otherwise conserved cell type.

#### Widespread gain and loss of gene programs

NMRs have the remarkable ability to survive long periods in hypoxic environments without the induction of hypoxia-induced cell death across the brain^6^. We reasoned that gene expression underlying hypoxia-protective mechanisms would thus be widespread, including in the hypothalamus. To explore the presence of potential neuroprotective mechanisms, we examined the expression of hypoxia-related genes and hypoxia-inducible factor genes known to be associated with pro and anti-apoptotic responses to hypoxia.

We used the expression of hypoxia responsive genes (Table S7) to identify neuronal supertypes in which with expression that is largely lost or gained in NMRs (Fig. 2G). For example, *Acaa2* is highly expressed across most NMR supertypes and is more highly expressed in NMRs than mice, which directly suppresses BNIP3-mediated apoptosis during hypoxia^88^. Furthermore, *P2rx3* is an ATP-gated ion channel involved in hypoxia sensing^89^. Conversely, NMRs exhibit a loss of key genes linked to hypoxic vulnerability, including *Bad,* which promotes apoptosis, and *Egr1*, whose genetic ablation has been shown to reduce *Hif1a*-mediated apoptosis following brain injury^90,91^. Together, these findings suggest remodeling of gene programs that have previously been implicated in hypoxia responses, pointing to an altered transcriptional landscape of hypoxia susceptibility in NMRs.

The identification of four non-mutually exclusive models of innovation that recur across multiple hypothalamic cell types provides candidate molecular mechanisms for unique behaviors and physiological adaptations in NMRs. These results are consistent with a view that species-specific phenotypes can arise through transcriptional remodeling of conserved cell types.

### Transcriptional signatures of eusocial status

In NMRs, reproduction is suppressed in adult subordinate individuals. This can be reversed following the loss of a queen, when some subordinates undergo puberty and acquire reproductive status. Status differences are thus likely regulated by sex hormone-induced gene expression within existing cell populations rather than more radical shifts in cell type composition. To address this, we systematically profiled gene expression in hypothalamic cell types in breeder and adult subordinate NMRs and assessed changes in gene expression related to social status in males and females separately (statusDEGs). We detected 916 statusDEG-cell type combinations in males and 710 in females (absolute log2 fold-change >1, FDR<0.05; Fig. 3A-B, S26, Tables S8-9). Every cell type had statusDEGs, although some cell types exhibited as few as 1-2. Thus, all functionally annotated cell types had nonzero statusDEGs, indicating status identity is associated with cell type-specific transcriptional differences across the hypothalamus. The largest number of statusDEGs occurred in i-ARC3_TIDA in males (383 statusDEGs). This cell type is an ortholog of murine TIDA neurons that control prolactin release, which has been implicated in reproductive suppression by the queen pheromone isopropyl myristate^12,92^. Sixteen cell types contained overlapping statusDEGs in both males and females. These cell types are implicated in functions that may reflect changing physiological and behavioral needs as animals ascend from subordinate to breeder status, including feeding and satiety (i-ARC1_Agrp/Npy, i-ARC2_KNDy, e-VMH1_Lepr, e-VMHvl1_Dlk1, and e-VMHvl2_Satb2), and parenting (i-POA6_Gal/Calcr). Strikingly, there were also overlapping statusDEGs across sexes in cell types implicated in functions that are thought to be divergent in NMRs, namely reproduction (i-POA5_Kiss1/Th), thermoregulation (e-POA1_Sncg/Opn5), neuromodulation (e-PVH5_Oxt), and thirst (e-POA2_Etv1/Agtr1a)^32,34,77^.

**Figure 3:**
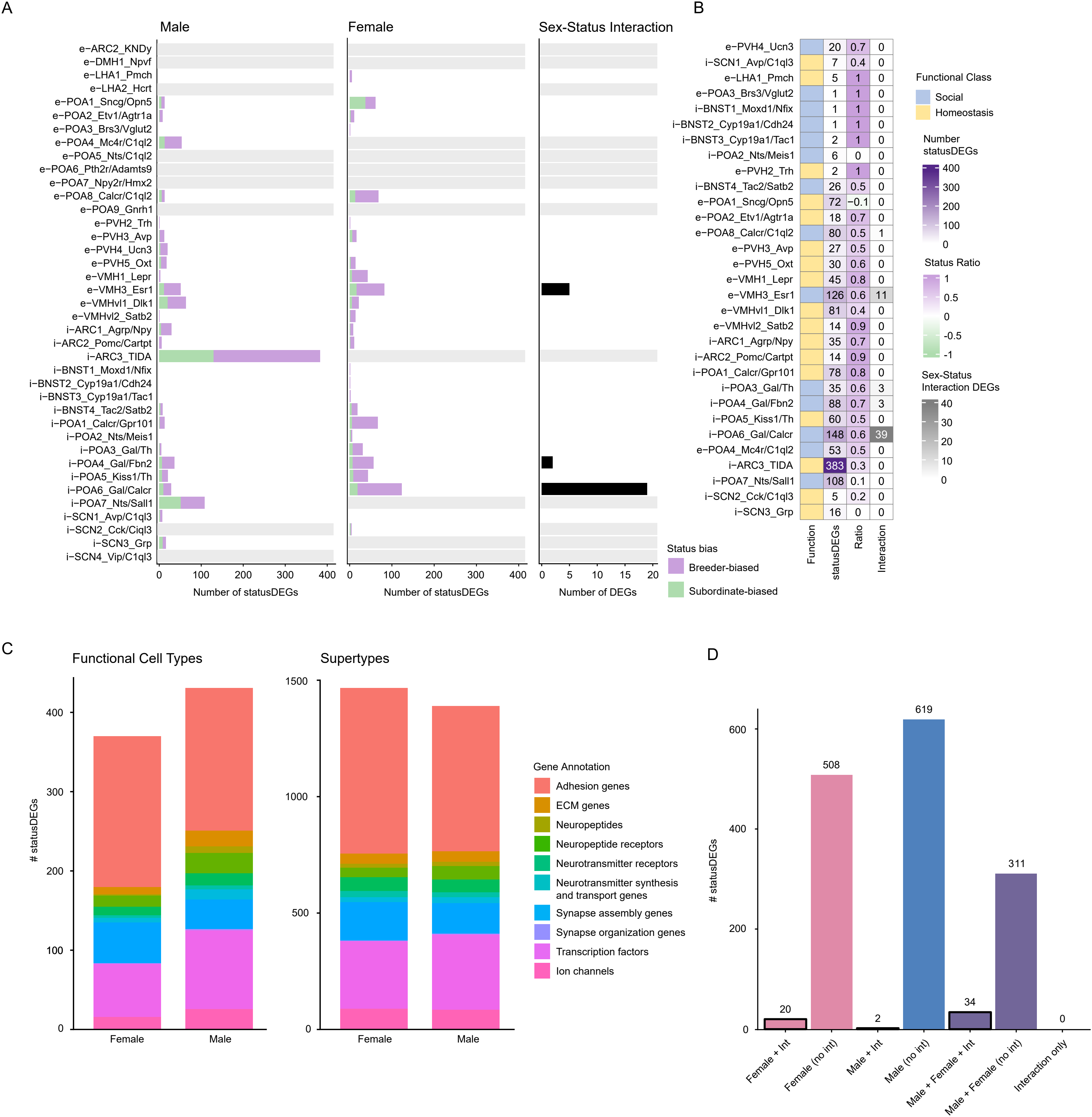
Cell type-specific gene expression changes associated with reproductive status in in male and female NMRs. A) Number of subordinate (green) and breeder (purple)-biased statusDEGs (FDR < 0.05, abs(logFC) > 1, B > 0) by functionally annotated cell type in males (left) and females (middle) and number of sex-status interaction DEGs by functionally annotated cell type (right). Cell types with insufficient samples to perform a differential expression analysis are denoted with gray bars. B) Summary of status module, cell type functional class, number of statusDEGs, ratio of breeder-biased to subordinate-biased statusDEGs, and sex-status interaction DEGs by functionally annotated cell type. C) Classifications of statusDEGs into gene annotation classes in males and females by functionally annotated cell type and supertype. Genes that fall into the “other” annotation class are not displayed. D) Comparison of statusDEGs versus sex-status interaction DEGs. Bars outlined in black indicate genes that are differentially expressed both as a statusDEG and a sex-status interaction DEG. Bars that are not outlined indicate genes that are statusDEGs in a sex but not sex-status interaction DEGs. There are no sex-status interaction DEGs that are distinct from statusDEGs.

We classified statusDEGs into gene annotation classes, a combination of GO categories and manually curated category specific gene lists, and found that adhesion genes and transcription factors were the most abundant (Fig. 3C, Table S10). All of the gene annotation classes contributed to statusDEGs in both sexes at both the functionally annotated cell type and supertype level, with synapse organization genes being the smallest gene class and adhesion genes and transcription factors being the most abundant.

Although our data also identified distinct sets of statusDEGs in males and females, this could be partly due to limited statistical power. We therefore performed a formal statistical test of sex differences in statusDEGs (sex by status interaction, Fig. 3A). This analysis identified 56 genes with significant sex differences in status-dependent expression in three cell types. We found that sex-status DEGs are detected only in cell types implicated in social functions in murine orthologs, including aggression (e-VMH3_Esr1), social drive (i-POA4_Gal/Fbn2), and parenting (i-POA_Gal/Calcr)^39,43,93,94^. Furthermore, we found that all sex-status interaction DEGs were statusDEGs (Fig. 3D, S26). Importantly, the size of the functional cell types limits statistical power for interaction analysis, and the addition of further data may increase the number of sex-status DEGs that reach significance thresholds. These data suggest that the status transition might be mediated by overlapping but distinct mechanisms in males and females. The presence of sex-specific status transition pathways led us to further examine genes with sexually dimorphic expression patterns in breeder and adult subordinate NMRs.

### The emergence of sex differences in NMR breeders

Previous studies have reported few sex differences in adult subordinate NMR behavior, physiology, and morphological characteristics, suggesting that the pubertal transition is necessary for the emergence of sex differences, including transcriptional sexual dimorphisms (sexDEGs), in the hypothalamus^14–22,95^.

We found that breeders have more cell types exhibiting sexDEGs and more sexDEGs within most cell types in both functionally annotated cell types and supertypes. We detected 429 autosomal sexDEGs-cell type pairs in breeders and 105 in adult subordinates in functionally annotated cell types (log2FC value greater than 1 and FDR < 0.05, Fig. 4A-B, S28), reflecting the emergence of secondary sex characteristics as a subordinate transitions into a breeder. Furthermore, our sex-status interaction analysis revealed that 43 sexDEGs-cell type pairs are acquired in the transition from subordinate to breeder status whereas only 2 are lost (Fig. S27). These data highlight the developmental reproductive neoteny of NMRs, in which sexual differentiation can be controlled by social environment well into adulthood.

**Figure 4:**
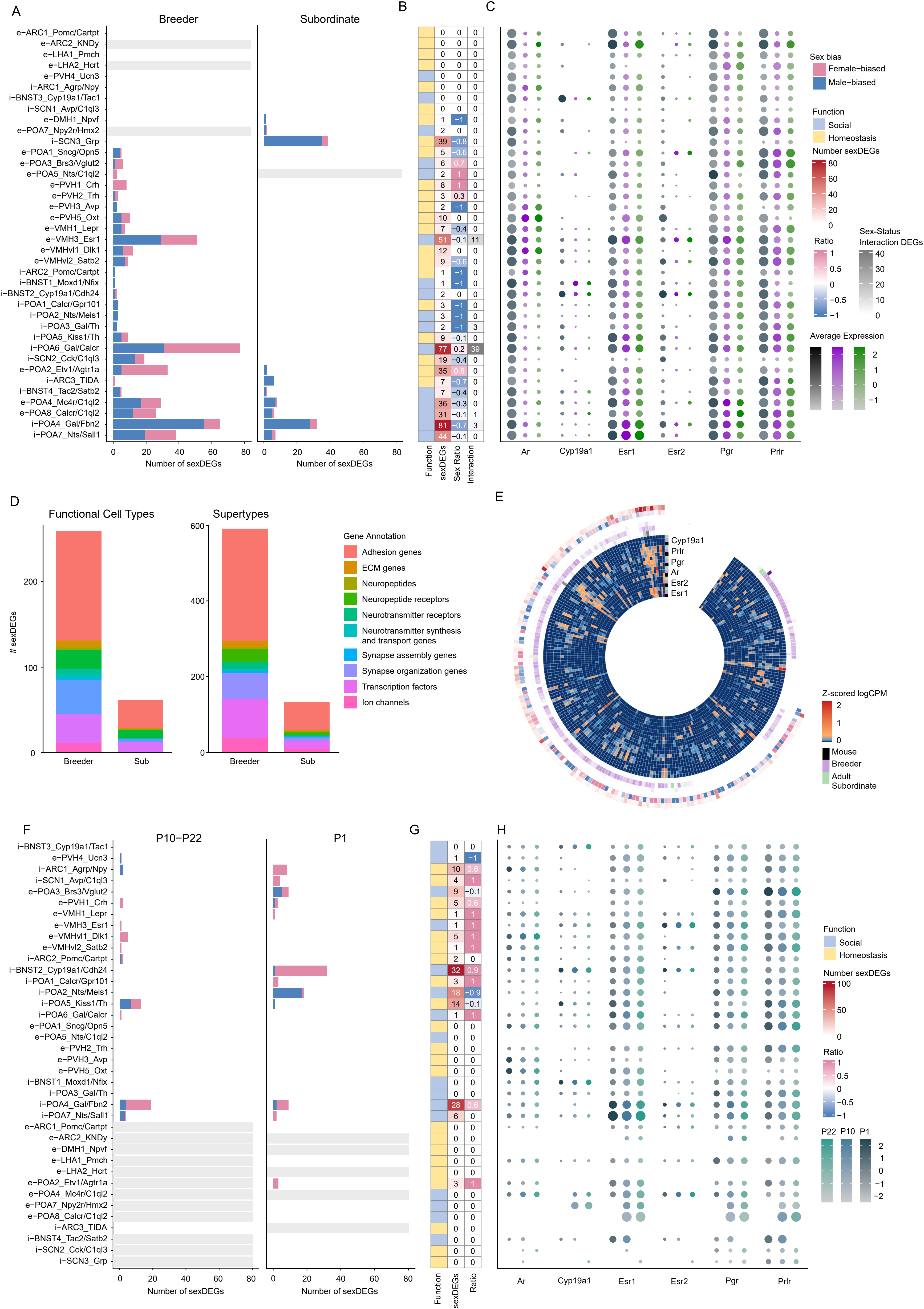
Sex differences in cell type specific gene expression in breeder and adult subordinate NMRs. A) Number of female (pink) and male (blue)-biased sexDEGs (FDR < 0.05, abs(logFC) > 1) by functionally annotated cell type in breeder (left) and adult subordinate (right) NMRs. Cell types with insufficient samples to perform a differential expression analysis are denoted with gray bars. B) Summary of sex module, cell type functional class, number of sexDEGs, ratio of male-biased to female-biased sexDEGs, and sex-status interaction DEGs by functionally annotated cell type. C) Expression of sex hormone signaling genes in mouse (black), breeder NMR (purple), and subordinate NMR (green) functionally annotated cell types. D) Classifications of sexDEGs into gene annotation classes in males and females by functionally annotated cell type and supertype. Genes that fall into the “other” annotation class are not displayed. E) Summary of sex module, number of sexDEGs, sexDEG ratio, status module, number of statusDEGs, statusDEG ratio, number of sex-status interaction genes, and expression of sex hormone signaling genes in mouse (black), breeder NMR (purple), and adult subordinate NMR (green) across supertypes. F) Number of female (pink) and male (blue)-biased sexDEGs (FDR < 0.05, abs(logFC) > 1) by functionally annotated cell type in juvenile P10 and P22 (left) and P1 (left) NMRs. Cell types with insufficient samples to perform a differential expression analysis are denoted with gray bars. G) Summary of developmental sex module, cell type functional class, number sexDEGs, and ratio of male-biased to female-biased sexDEGs by functionally annotated cell type. H) Expression of sex hormone signaling genes in P1 (dark blue), P10 (blue), and P22 (teal) NMR functionally annotated cell types.

We categorized sexDEGs into gene annotation classes, including adhesion genes, extracellular matrix (ECM) genes, neuropeptides, neuropeptide receptors, neurotransmitter receptors, neurotransmitter synthesis and transport, synapse assembly genes, synapse organization genes, transcription factors, ion channels, and “other” (Fig. 4D, Table S8). In breeders, we found that sexDEGs were detected from all gene annotation classes at both the functionally annotated cell type and supertype levels. Adult subordinates had sexDEGs in all classes at the supertype level but the functionally annotated cel type level did not exhibit any synapse assembly gene or ion channel sexDEGs, likely reflecting that these genes were differentially expressed in other cell types. Adhesion genes and transcription factors were the largest classes of sexDEGs across both statuses and levels of clustering, which may suggest sex specificity in circuit and developmental programming, respectively.

Like in mice, we observed that most of the cell types without sexDEGs are implicated in homeostatic functions, suggesting that basic homeostatic functions do not differ between sexes (Fig. 4B)^47^. Interestingly, one of the two socially-implicated functionally annotated cell types with no significant sexDEGs is i-BNST3_Cyp19a1/Tac1, which maps to the murine sexually dimorphic population of the BNSTpr^96,97^. Conversely, all of the cell types which had significant sexDEGs detected in both subordinates and reproductive adults are implicated in social functions. Most of these cell types are orthologous to murine clusters associated with mating (e-POA8_Calcr/C1ql2 and i-POA7_Nts/Sall1) and social drive (e-POA4_Mc4r/C1ql2 and i-POA4_Gal/Fbn2)^43,93^. More cell types have male-biased than female-biased gene expression, suggesting that sex specificity in the NMR hypothalamus is dominated by male-specific expression. The presence of overlapping sexDEGs between adult subordinate and breeder NMRs suggests that some sexual dimorphisms are consistent across statuses.

The supertypes with the most statusDEGs and sexDEGs had the highest combined expression of sex hormone receptor expression, driven by *Esr1*, *Pgr*, and *Prlr*, suggesting a role for hormone signaling in coordinating status- and sex-dependent transcriptional remodeling (Fig. 4E).

The transition from adult subordinate to breeder status coincides with an expansion of detected sexually dimorphic gene expression, supporting a model in which hypothalamic sexual differentiation is contingent solely upon the pubertal transition instead of the two-step canonical model which includes the perinatal organizational male-specific testosterone surge. Indeed, mice show the highest numbers of sexDEGs in the POA at P10, underscoring powerful transcriptional activation by neonatal sex hormones^47^. Conversely, NMRs show relatively few hypothalamic sex differences until the transition to breeder status. This might be explained by two non-mutually exclusive hypothesis: either NMR hypothalamic cell-types lack expression of sex hormone receptors and aromatase or NMRs lack the neonatal testosterone surge that mediates the emergence of sex differences.

We thus examined expression of sex hormone receptors and aromatase in snRNAseq data obtained from P1, P10, P22, adult subordinate, and breeder NMRs (Fig. 4C,H). Expression of genes necessary for the masculinizing effect of perinatal testosterone (*Esr1*, *Esr2*, *Ar*, *Pgr*, *Prlr*, and *Cyp19a1*) is largely consistent across breeder, adult subordinate, P22, P10, and P1 NMRs. Additionally, in adults, *Ar* expression is reduced across most cell types in NMRs as compared to mice, and *Esr2* shows cell type-specific loss of expression in NMRs.

Using the same methods as for adult NMRs, we looked for sexDEGs in P1, P10, and P22 NMR cell types. Due to an insufficient number of female samples in the P10 and P22 timepoints, these samples were combined into one “juvenile” analysis with the timepoint regressed out. We found 93 sexDEG-cell type pairs in P1 NMRs and 51 in P10-P22 NMRs, underscoring the necessity of the pubertal transition for the emergence of most sexDEGs (Fig. 4F, S28-29).

In contrast from the adult statuses, the majority of developmental sexDEGs are female-biased (Fig. 4G). i-BNST2_Cyp19a1/Cdh24 exhibits the greatest number of developmental sexDEGs. This cell type is sex variable in the murine ortholog and has not been developmentally characterized in mice. Strikingly, i-BNST3_Cyp19a1/Tac1 has no sexDEGs detected at any timepoint, despite the consistent expression of *Cyp19a1* and the sex hormone receptors developmentally and in both adult statuses. Additionally, i−POA7_Nts/Sall1 and i−POA4_Gal/Fbn2 were found to have sexDEGs at every timepoint tested, suggesting that these cell types may have sex-specific functions and mechanisms throughout development.

Collectively, these findings suggest that genes required for hormone-dependent hypothalamic sex differentiation are broadly conserved in NMRs. Therefore, the reproductive neoteny of NMRs may reflect a loss of neonatal testicular hormones rather than the disruption of hormone response pathways.

## DISCUSSION

The evolutionary emergence of novel traits is a fundamental but poorly understood aspect of biology^98^. NMRs show several extreme behavioral and physiological deviations from closely related rodent species, providing an opportunity to uncover the mechanistic underpinnings of novel traits, many of which are controlled by genetically identifiable neuronal populations in the hypothalamus. Here, we used snRNA-seq to examine hypothalamic cell types across reproductive states and sexes in NMRs and compared them to their orthologs in mice.

First, we discovered largely conserved cell type identities compared to mice with key differences in marker gene expression likely to have functional effects. Notably, these comparisons were greatly aided by a new genome assembly with improved gene annotation revealing the expression of multiple genes previously thought to be lost in NMRs^55^. These results add to the growing body of evidence of cell type conservation in the hypothalamus, underscoring its importance for organismal survival^68,69,73,75^. Our findings are consistent with models of behavioral innovation derived from insect research, in which modulation of evolutionarily conserved cell types is sufficient to produce behavioral change^99,100^. Importantly, our data provides a resource for the functional manipulation of cell types in NMRs to establish functional similarity or divergence from their murine orthologs. The generalizability of rodent molecular genetic tools, including viral vectors for gene manipulation, promises to accelerate the functional interrogation of NMR hypothalamic cell types.

Second, we discovered exemplars of four distinct modes of cell type divergence: cell type-specific reduction of functionally important marker gene expression, novel cell types that have not been observed in other mammals, and broad pan-cellular gains or losses of genes that may confer physiological advantages. NMR orthologs of murine hypothalamic dopaminergic cell types show a marked reduction of Tyrosine hydroxylase (*Th*)-expressing neurons indicating a loss of dopamine from these neurons. This loss is likely mediated by the loss of region-specific transcription factors regulating Th expression. In mice, dopamine release from anterior hypothalamic dopaminergic neurons is necessary for mating drive, sexual satiety, and maternal behavior^37,101,102^. While mating drive and sexual satiety have not been systematically studied in NMRs, parental and alloparental behavior is prominently displayed by both breeders and subordinates, indicating that dopamine loss can either be compensated for by other mechanisms, or that dopamine plays a more subtle role in the modulation of parental behaviors than previously thought. We cannot rule out that the role of TH might also have been co-opted by a distinct enzyme, though we find robust *Th* expression in midbrain VTA dopaminergic neurons, which were also included in our dataset. Next, we observed three neuronal populations expressing the peptide Agouti Related Peptide (*Agrp)*, of which one corresponds to the murine *Agrp/Npy* expressing cell type that regulates feeding and energy metabolism. NMRs have two additional populations that do not have mouse orthologs: an *Npy*-negative hybrid glutamatergic/GABAergic cell type and an *Agrp/Tac1* cell type. The ectopic expression of *Agrp* might have consequences for energy metabolism through postsynaptic actions on melanocortin receptors across the hypothalamus^103^. Additionally, AgRP can suppress gonadotropin release and delay puberty, which are key factors in the maintenance of NMR eusocial hierarchy^104,105^. NMRs are known for their ability to withstand extreme hypoxia without notable cell death^106^. We discovered pan-neuronal changes in the expression of genes regulating the hypoxia response, enhancing hypoxia sensing and disrupting cell pathways during hypoxic environments. It will be interesting to see if these hypoxia protective programs are deployed across the brain in NMRs. Our analyses this reveal several modes of cell type divergence, raising new hypotheses about the origins of diverse adaptations in NMRs.

Third, we identified status-dependent gene expression differences in NMR orthologs of functionally relevant murine cell types. StatusDEGs were found across all functionally annotated cell types, suggesting that social behavior, homeostasis, and reproduction-controlling cell types are all transformed by the transition to breeder status. Notably, a majority of statusDEGs are breeder-biased, consistent with the notion that status changes are a result of transcriptomic de-repression. Arcuate TIDA neurons were found to have the most statusDEGs, which is consistent with their role in prolactin release which has been recently implicated in the effects of the queen pheromone suppression of reproductive maturation of subordinates^12,83,92^. These data, combined with our finding of reduced dopamine production, position ARC TIDA neurons as an important target for future studies of eusocial hierarchy regulation. Our data also lay the groundwork to examine the mechanisms of status ascension in males, about which we know relatively little.

Finally, we found very few cell type-specific sexDEGs in adult subordinate NMRs, with differences emerging following transition to breeder status. Analysis of transcriptomic profiles from perinatal (P1) and adolescent (P10-P22) NMR hypothalami revealed strikingly few sexDEGs. Previous studies of developmental sex differences in hypothalamic cell types have revealed large numbers of cell type-specific sexDEGs resulting from the perinatal male specific testosterone surge^47,97^. We observed expression of sex hormone receptors and aromatase in perinatal and adolescent NMRs, indicating that the lack of sex differences is most parsimoniously explained by the loss of the perinatal testosterone surge. These conclusions are consistent with studies showing that morphological genital sexual dimorphisms, which are strongly modulated by perinatal testosterone, are specifically lost in NMRs compared to closely related species^17,107^. We believe that this finding positions NMRs as the only mammals studied to date that lack the perinatal organizational sex hormone surge. This discovery has important implications for the putative role of early-life hormonal surges in the development of adult behavior. Recent transcriptomic studies in mice indicate that neonatal sex hormone surges in males lead to a sustained gene regulation program and masculinized neural connectivity which is later activated by pubertal sex hormone release^97,108^. NMRs provide a contrast to this model, wherein pubertal sex hormone surges during status transitions are solely responsible for the activation of sex specific mating circuits. The absence of a neonatal masculinizing drive might serve to promote subordinate colony supporting behaviors such as alloparenting, foraging, and defense by both sexes^109^. These results further extend studies in mice indicating that males and females retain the ability to show behaviors typical of the opposite sex despite quantitative hormone-induced sex differences in brain circuitry^35,110^.

We therefore suggest that reproductive neoteny in NMRs was enabled by a loss of the canonical perinatal sex hormone surge, providing a permissive landscape for a eusocial hierarchy to evolve. Such a hormone-dependent mechanism shows striking similarity with carpenter ants, in which eusocial status is determined by changes in neuropil hormonal access through blood brain barrier permeability^111^. More generally, our results add to the body of work showing that reproductive innovations can emerge from modifications of peripheral hormonal control rather than large scale changes in central neural circuits^112^.

## ACKNOWLEDGMENTS

We thank members of the Bambah-Mukku lab for discussion and feedback on experimental design, analyses, and results. We thank Jack Olmstead for assistance with single nucleus library preparation. We acknowledge the Social Sciences Computing Facility (SSCF) at UC San Diego for providing technical support and computational resources. This research utilized the Social Sciences Research and Development Environment (SSRDE) cluster. This publication includes data generated at the UC San Diego IGM Genomics Center utilizing an Illumina NovaSeq X Plus that was purchased with funding from a National Institutes of Health SIG grant (#S10 OD026929). This work was funded by the National Institute of Health (NIH) (Director’s New Innovator Award (DP2HD118871) and R00HD092542 to D.B-M, a Ruth L. Kirschstein National Research Service Award (F31 HD116554) and UCSD Genetics Training Program Grant (T32GM145427) to E.C-C, U01 AG076791 to E.A.M), a Hellman Society Fellowship to D.B-M, a Whitehall Foundation Fellowship to D.B-M, the National Science Foundation (NSF grant number 2201647 to T.J.P, Natural Sciences and Engineering Research Council of Canada (NSERC) to MMH (RGPIN-2024-05755), Canadian Institutes of Health Research (CIHR) to MMH and MDW (FRN 173488) and the NSERC-PDF scholarship and the McLaughlin Centre Scholars Grant to D.J.S.

## AUTHOR CONTRIBUTIONS

D.B-M. conceived the study and supervised the project. E.C-C. performed all experiments and computational analyses with input from E.A.M. S.B. and T.J.P provided tissue. D.J.S, M.M.H., and M.D.W provided an annotated NMR reference genome. D.B-M. and E.C-C. wrote the paper with input from other authors.

## ETHICS DECLARATIONS

The authors declare no competing interests.

## METHODS

### Animals

For sequencing, NMR brains of male and female P1, P10, P22, subordinate adults (between 9 months and 2 years), and breeder adults (1 year) were obtained from colonies maintained at the University of Illinois, Chicago. All experiments and procedures complied with guidelines set by the University of Illinois at Chicago Institutional Animal Care and Use Committee (IACUC), the University of California San Diego IACUC and all applicable NIH guidelines for the care and use of animals.

### Single nuclei sequencing

Brains were dissected, fresh frozen, and stored at -80°C until dissection. The hypothalamus was dissected in a Thermofisher HM550 Cryostat at -20°C using visible anatomical landmarks. Tissue was collected from thick sections starting at the anterior boundary of the medial nucleus of the preoptic area (MnPO), based on the morphology of the anterior commissure, to the posterior boundary of the mammillary body, based on the shape of the mammillary body. Dissected tissue was pooled into samples in protein lo-bind 1.5mL tubes and stored at -80°C until sample fixation.

For sample fixation, 5-6 samples were prepared simultaneously, with multiple groups prepared in parallel. Dissected tissue from 2-4 NMRs were pooled for each sample (Table S1). The dataset consists of 3 breeder and 6 adult subordinate samples. Each breeder sample contains one male and one female. Five adult subordinate samples contain two animals of one sex, and adult subordinate sample 6 contains two male and two female animals.

Nuclei preparation was modified from previous work^54^. Samples were dounce homogenized 8-10 times in a 3mL Potter-Elvehjem Tissue Grinder on ice in lysis buffer (Sigma-Aldrich), rested on ice for 5 min, and centrifuged in a swinging bucket centrifuge at 500g for 5 min. The supernatant was discarded and pellet was resuspended in 1% BSA (Gibco) in 1X PBS (Gibco) with 40U/uL RNAsin (Roche). Samples were spun, supernatant discarded, and pellets resuspended again to wash nuclei. Resuspensions were passed over 70µm then 20-30µm filters.

Nuclei were counted using a hemocytometer followed by primary fixation using a Parse Biosciences nuclei fixation kit (v2). Following fixation, library preparation was carried out using Parse Biosciences Mega kits (v2, v3) as per the manufacturer’s protocol. Libraries were sequenced as paired-end 100bp reads with 5% PhiX on an Illumina NovaSeq X Plus 25B to a depth of approximately 45,000 reads per nucleus.

### Single-nucleus RNA-sequencing analysis

Illumina sequencing reads were aligned to the mHetGla1.1 NMR reference genome using the Parse Biosciences Trailmaker software^55^. For the first sequencing run (adult subordinate samples 1-5), the median transcripts and genes per cell were 13,163 transcripts and 4,941 genes, and the mean reads/cell was 43,176. For the second sequencing run (adult subordinate sample 6, breeders, and postnatal development timepoints), the median transcripts and genes per cell were 9,848 transcripts and 4,113 genes, and the mean reads/cell was 45,067.

The R package Seurat v5 was used for snRNA-seq analysis^56^. For each sample, nuclei with less than 250 genes were discarded, and genes expressed in fewer than 10 nuclei were also removed from further analysis (Fig. S1-4). Nuclei with greater than 100,000 total counts, 20% of counts belonging to one gene, 10% counts belonging to ribosomal genes, or 1% of counts belonging to IEG, apoptotic, or red blood cell genes were removed (Fig. S5-12)^54^. DoubletFinder was used to calculate doublet scores with an expected doublet rate of 6-15%, depending on the kit size and Parse Bioscience recommendations, and nuclei with a doublet score greater than 0.3 were discarded (Fig. S13-16)^57^. Samples within each timepoint were log normalized and integrated using Harmony (version 1.2.4)^58^. Integrated data was classified into excitatory neurons, inhibitory neurons, and glia based on the expression of known marker genes (Fig. S17, Table S2). Nuclei expressing *Slc17a7* were designated as non-hypothalamic cells and removed^59^. Furthermore, genes with a high likelihood of being pseudogenes (designated as “pseudogene” by P-GRe pipeline and containing “-COPY” or “Mikado” were removed)^60^. A total of 413,206 cells were sequenced and passed quality control criteria (Table S3). snRNA-seq data from P1, P10, P22 male and female hypothalami were processed using the same pipeline and QC thresholds as the adult data.

### Defining cell types

Cell type annotations were transferred from the Allen Brain Cell (ABC) Atlas reference dataset (20250630 release) to the NMR dataset using the Seurat label transfer workflow in a hierarchical manner^61,62^. Reference data consisted of cells from the ABC atlas in hypothalamic classes: 11 CNU-HYa GABA, 12 HY GABA, 13 CNU-HYa Glut, 14 HY Glut, 15 HY Gnrh1 Glut, and 16 HY MM Glut. Excitatory and inhibitory neurons as well as statuses (breeder and adult subordinate) were label transferred separately.

Prior to label transfer, both reference and query objects were standardized for SCTransform-based integration. All objects were normalized with SCTransform, followed by principal component analysis (50 principal components). UMAP embeddings were generated (for NMR data, embeddings were calculated based on the Harmony integrated reduction) and nearest neighbor graphs constructed. To reduce error from small cell types, ABC subclasses represented by fewer than 60 cells were excluded. SCTransform variable features present in both NMR and ABC objects were used for anchor identification and label transfer.

Label transfer was performed using Seurat’s PrepSCTIntegration, FindTransferAnchors, and TransferData functions with SCT normalization. Annotation proceeded sequentially through four hierarchical levels: first, class identities were assigned to all cells. Within each unique class, contributing subclasses were assigned. Within each subclass and supertype, supertypes and clusters were assigned, respectively. At each hierarchical level, the reference and query datasets were subset according to the label assigned at the preceding level, and label transfer was performed within corresponding cell types. Maximum prediction scores reported by TransferData were retained as confidence metrics for each annotation level (Fig. S18).

To accommodate high variability in the sizes of cell types across species and hierarchical cell type levels, several parameters were modified from Seurat defaults. Class-level transfer used k.anchor = 5 and k.weight = 100. Subclass-level transfer used k.anchor = 10 and k.weight = 75 (with the exception of 15 HY Gnrh1 Glut, which used k.anchor = 3, k.weight = 20 due to the documented sparsity of the population). Supertype-level transfer used k.anchor = 15 and k.weight = 50, and cluster-level transfer used k.anchor = 20 and k.weight = 30. Class, subclass, and supertype transfers were conducted using PCs 1-50, whereas cluster-level transfers used PCs 1-30. To avoid unreliable assignments in small populations, label transfer was not performed when either the ABC or NMR subset contained fewer cells than required for the selected k.anchor, k.weight, or PCA dimensions (i.e., fewer than 51 cells for transfers using PCs 1-50). Additionally, label transfer did not occur in a cell type if the number of identified anchors was smaller than the specified k.weight.

### Defining regions and functional celltypes

Regions were defined based on the anatomical location of ABC subclasses (Table S5). Functionally annotated cell types were based on ABC supertypes and clusters. The correlation between ABC cell types and functionally annotated cell types was assessed using a combination of marker genes and label transfer from Kaplan et al. 2025 (Table S6). Supertypes and clusters assigned to a functionally annotated cell type in ABC were assigned to the same functionally annotated cell type in NMR datasets, regardless of marker gene expression in NMRs.

### Determination of cellular and sample sex identity

Cells were sexed either by sample assignment or gene expression. Adult subordinate NMR samples 1-5 were sex-specific and all cells were assigned as male (samples 2 and 3) or female (samples 1, 4, and 5). To sex cells in samples that had pooled males and females, optimal parameters were obtained using the adult subordinate data as ground truth. Y chromosome genes were screened and those with nonzero expression (*ENSHGLG00000033351*, *ENSHGLG00000047107*, and *Ddx3y*) were retained. *Xist* is commonly used for determining cell sex but was found to be approximately equally expressed in male and female samples. A grid search for minimum log2CPM expression and number of expressed Y genes was performed, revealing that an expression threshold of 0.63 in one or more genes predicted sex with highest accuracy (96%). These parameters were used to denote sexes in breeder, adult subordinate sample 6, P22, P10, and P1 cells.

### Conservation of transcription factor expression

A list of mouse transcription factors (TFs) was obtained from the Catalog of Inferred Sequence Binding Preferences (Version 2.00)^63^. FindAllMarkers (adjusted p-value < 0.05 and log2FC threshold 0.5) was used to identify positive TF markers of each region. A marker score, defined as the product of the log2FC and percent of cells within the region expressing the gene, was calculated for each gene. TF markers of each region were defined as the three genes with the highest marker score. Expression of each marker TF was visualized in each region by dataset, where a gene must be expressed in 5% of cells in the region to appear on the plot.

### Correlation of orthologous cell types

For correlation analyses, all objects were log normalized and FindVariableFeatures identified the 2000 highest variable genes (HVGs). HVGs in both datasets being compared were retained. GeneMeanNorm assays were created by normalizing gene expression in each cell to the average expression of that gene across all cells. Data was pseudobulked using AggregateExpression of the GeneMeanNorm assay in each cell type being compared (functionally annotated cell type, supertype, and glia). Spearman correlation coefficient was calculated between each pair of cell types. For visualization, heatmaps were row normalized.

### Th analysis

Anatomically defined dopaminergic populations were identified in ABC data by identifying supertypes with *Th*, *Slc6a3*, *Slc18a2*, and *Ddc* expression. Regional identities were used to classify these supertypes into A11 (Arcuate Nucleus), A12 (Posterior hypothalamic nucleus), A13 (Zona Incerta), A14 (Anteroventral Periventricular Nucleus and Preoptic Area), or A15 (Paraventricular Hypothalamic Nucleus). Supertype delineations were used to assign anatomical dopaminergic identities in NMR datasets. Each population was subsetted, log normalized, and visualized.

VTA neurons were identified as an excitatory cluster that was spatially separated from hypothalamic neurons in UMAP space and expresses dopaminergic markers (*Th*, *Slc6a3*, *Slc18a2*, and *Ddc*). These cells were excluded from the main hypothalamic analysis.

### AgRP analysis

Murine *Agrp*-expressing neurons were defined as inhibitory neurons with log normalized expression of *Agrp* greater than 2.5. Cells were re-normalized using LogNormalize, FindVariableFeatures, ScaleData, RunPCA (10 PCs), FindNeighbors (dimensions 1-10), FindClusters (res = 0.1), and RunUMAP (dimensions 1-10). FindClusters resolution was selected to capture spatial distribution observed in UMAP space.

NMR *Agrp*-expressing neurons were defined as inhibitory or excitatory neurons with log normalized expression of *Agrp* greater than 0.25. Cells were re-normalized using LogNormalize, FindVariableFeatures, ScaleData, RunPCA (20 PCs), FindNeighbors (dimensions 1-20), FindClusters (res = 1), and RunUMAP (dimensions 1-20). FindClusters resolution was selected to capture spatial distribution observed in UMAP space. No substantial differences were observed between breeder and adult subordinate *Agrp* neurons, so cells were combined across statuses. Marker genes between *Agrp* subpopulations were identified using FindAllMarkers (only.pos = TRUE and adjusted p value < 0.05).

### Hypoxia analysis

Hypoxia-related genes were obtained from previous work and the Mouse Genome Database (GO:0001666, queried September 2026)^64,65^. For each dataset (Breeder, Adult Subordinate, and ABC), pseudobulk expression profiles were generated by summing transcript counts within neuronal supertypes (AggregateExpression). Only genes and supertypes shared between datasets were retained for analysis. Pseudobulk counts were normalized across the full transcriptome using edgeR log-transformed counts-per-million (logCPM; prior count = 1). For each gene, mean expression, expression range, and the fraction of supertypes expressing the gene above a logCPM threshold of 2 were calculated separately in NMR and mouse datasets. Genes were classified as NMR-specific if they were expressed in greater than 75% of NMR supertypes, less than 25% of mouse supertypes, and had a mean NMR expression greater than 4 logCPM. Conversely, mouse-specific genes were defined as genes expressed in greater than 75% of mouse supertypes, less than 25% of NMR supertypes, and with mean mouse expression greater than 4 logCPM.

### statusDEG analysis

Status-biased gene expression was assessed using a pseudobulk differential expression method implemented with edgeR (version 4.8.2) and limma (version 3.66.0)^66,67^. Mitochondrial genes as well as genes without an annotated chromosome were excluded.

Differential expression analyses were performed independently in males and females at the functionally annotated cell type and supertype levels. Within each level, for each cell type, cells were grouped by biological sample and status, and raw counts were then aggregated to generate pseudobulk expression profiles. To ensure sufficient biological replication, samples containing fewer than 10 cells in a cell type were excluded. Cell types containing fewer than 3 samples per sex were removed from the analysis. Additionally, cell types containing more than 40% of cells from one sample were removed from the analysis

Pseudobulk count matrices were analyzed using the edgeR-limma pipeline. Count data was normalized using trimmed mean of M-values (TMM) normalization (calcNormFactors). Gene expression filtering was performed using counts-per-million (CPM), retaining genes with CPM >0.3 in at least two pseudobulk samples. Cell types with fewer than 1,000 genes remaining after filtering were excluded from analysis.

For each cell type, differential expression was fit to a linear model using status as the predictor (expression ∼ status). Normalized count data was transformed using voom to estimate the mean-variance relationship before fitting linear models with limma. Empirical Bayes moderation was applied using eBayes. Resulting log-fold changes therefore represent breeder-biased expression relative to subordinates. statusDEGs were defined as genes with abs(logFC) > 1, Benjamini-Hochberg false discovery rate (FDR) < 0.05, and B > 0. Importantly, this analysis is restricted by small cell types and limited samples. The addition of further samples may reveal more statusDEGs that reach statistical significance.

### sexDEG analysis

Sex-biased gene expression in breeder and subordinate NMR datasets was assessed using a method similar to the statusDEG calculation described above. Notably, to minimize detection of sex differences driven solely by sex chromosome dosage, all Y chromosome genes were excluded as well as genes without a corresponding chromosome annotation. Mitochondrial genes were also removed. X chromosome genes were retained for analysis but only autosomal genes are displayed in main figures.

Differential expression analyses were performed independently in breeders and adult subordinates at the functionally annotated cell type and supertype levels. Within each level, for each cell type, cells were grouped by biological sample and sex. Samples containing fewer than 10 cells in a cell type were excluded, and cell types containing fewer than 3 samples per sex were removed from the analysis.

RNA expression was fit to a linear model using sex as the predictor (expression ∼ sex). Log-fold changes represent male-biased expression relative to females. sexDEGs were defined as genes with abs(logFC) > 1 and Benjamini-Hochberg false discovery rate (FDR) < 0.05. Downstream analysis and visualization was performed using autosomal genes. Again, this analysis is restricted by small cell types and limited samples. The addition of further samples may reveal more sexDEGs that reach statistical significance.

### Sex-status interaction DEGs

To identify genes exhibiting sex-dependent differences between breeder and subordinate animals, pseudobulk differential expression analysis was performed separately within each functionally annotated cell type and supertype. For each cell type, cells were pseudobulked by biological sample, status, and sex. Pseudobulks containing fewer than 10 nuclei were excluded. Cell types were retained for analysis only if they contained at least three pseudobulks in each of the four sex-status groups (Breeder Female, Breeder Male, Subordinate Female, and Subordinate Male). Pseudobulk expression matrices were generated and filtered using the same methods as described for sexDEGs and statusDEGs.

For each cell type, normalized counts were transformed using the voom method, and linear models were fit using limma. Sex, social status, and their interaction were modeled (expression ∼ sex * status) where Female and Subordinate were treated as reference levels. Empirical Bayes moderation was applied using eBayes.

Genes exhibiting significant sex-by-status interactions were identified from the interaction coefficient (sexM:statusBreeder), which tests whether the magnitude or direction of sex bias differs between breeders and subordinates. Statistical significance was assessed using Benjamini-Hochberg FDR correction, and genes with FDR < 0.05 were considered significant. Analyses were performed independently for each annotated supertype and functionally annotated cell type, and results were compiled across all tested cell types.

### Postnatal development sexDEG analysis

sexDEG analysis was performed in the same manner in P1, P10, and P22 animals as was previously described for adults, with the following exception: sexes of individual donors were not known due to the lack of visible sexual dimorphisms in juvenile NMRs. As a result, P10 and P22 each have only two samples containing female tissue. These timepoints were combined for differential expression analysis, with age regressed out (expression ∼ age + sex).

## SUPPLEMENTARY FIGURE LEGENDS

**S1.**
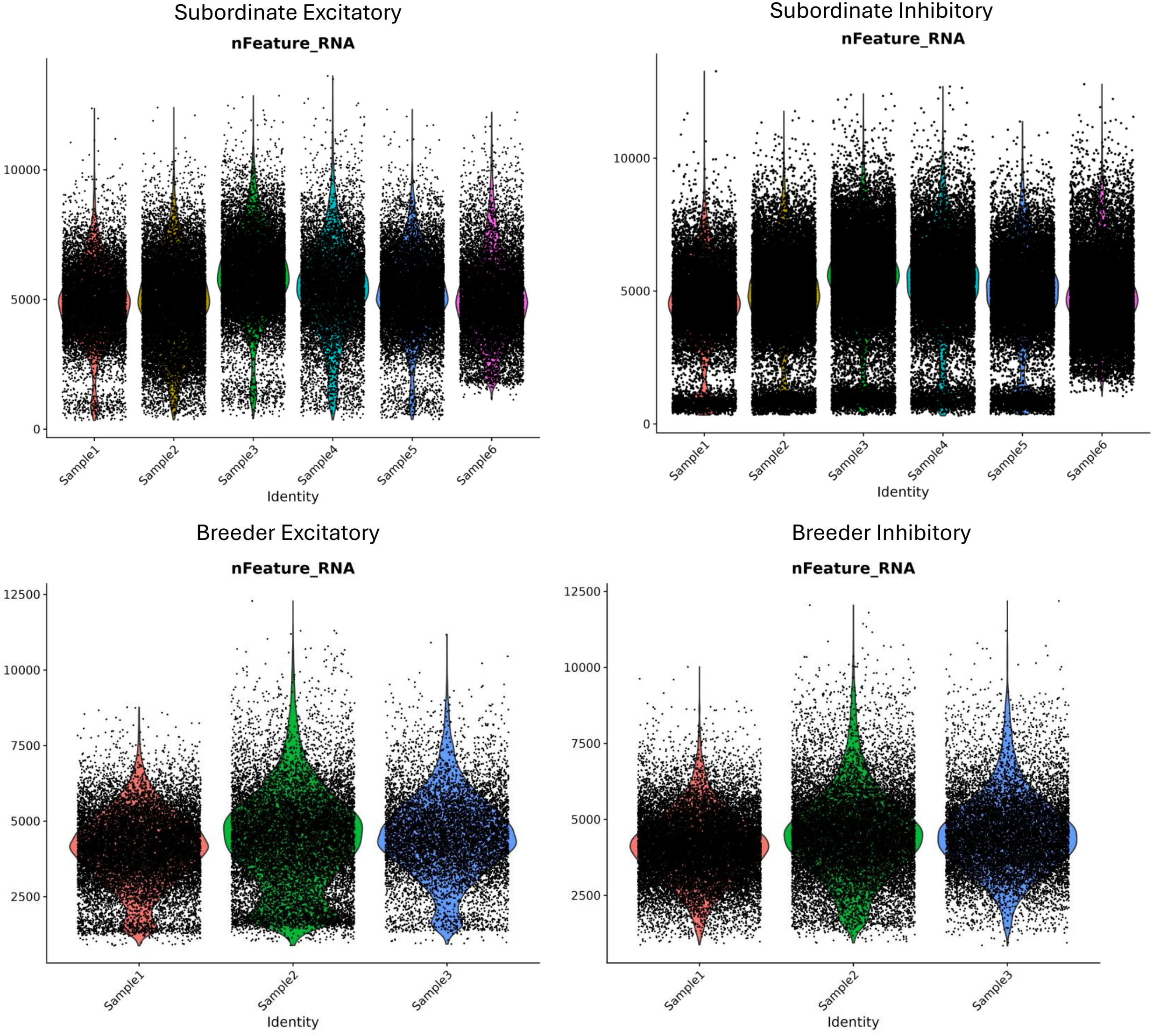
– Genes per cell by sample.

**S2.**
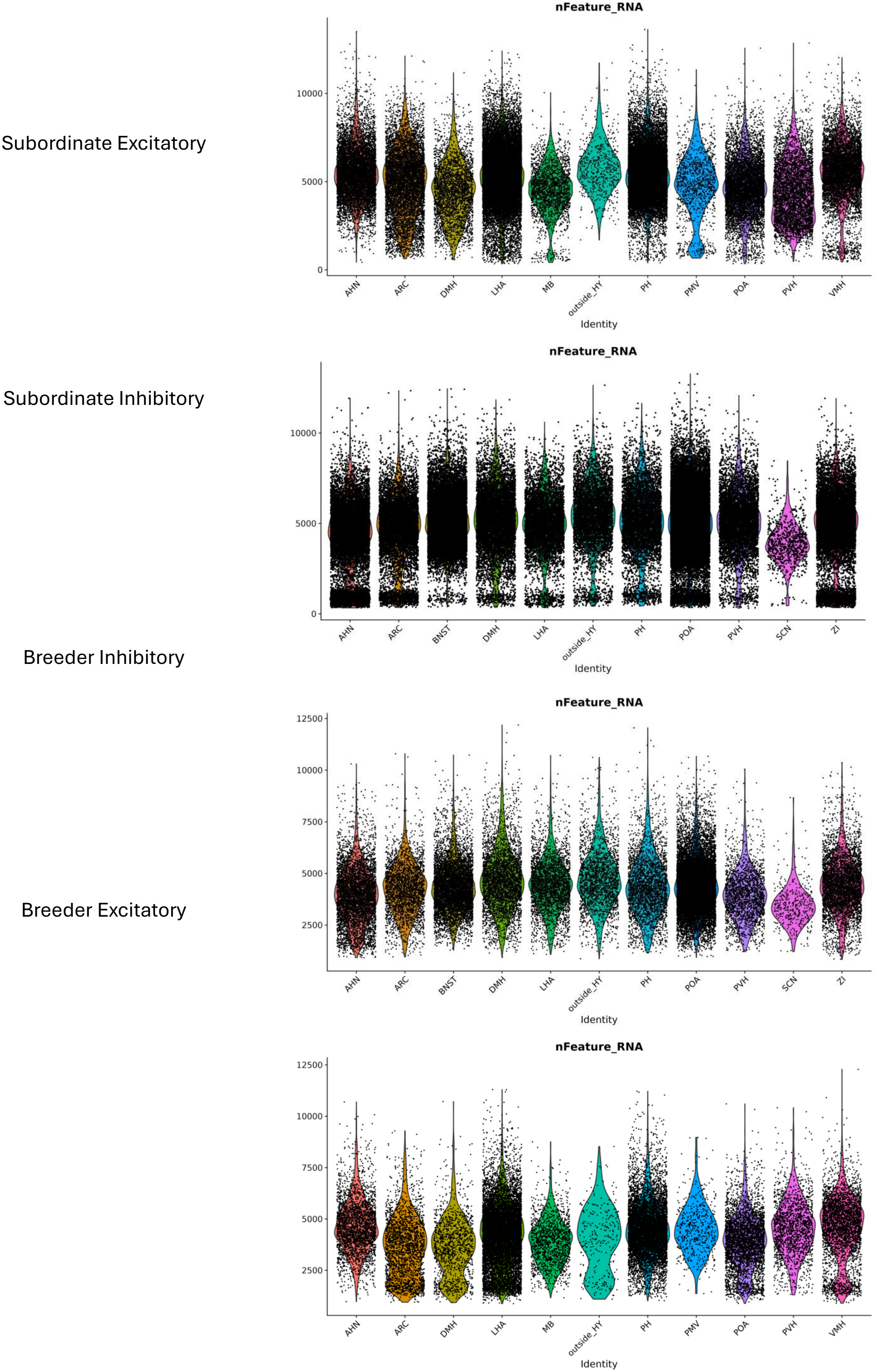
– Genes per cell by region.

**S3.**
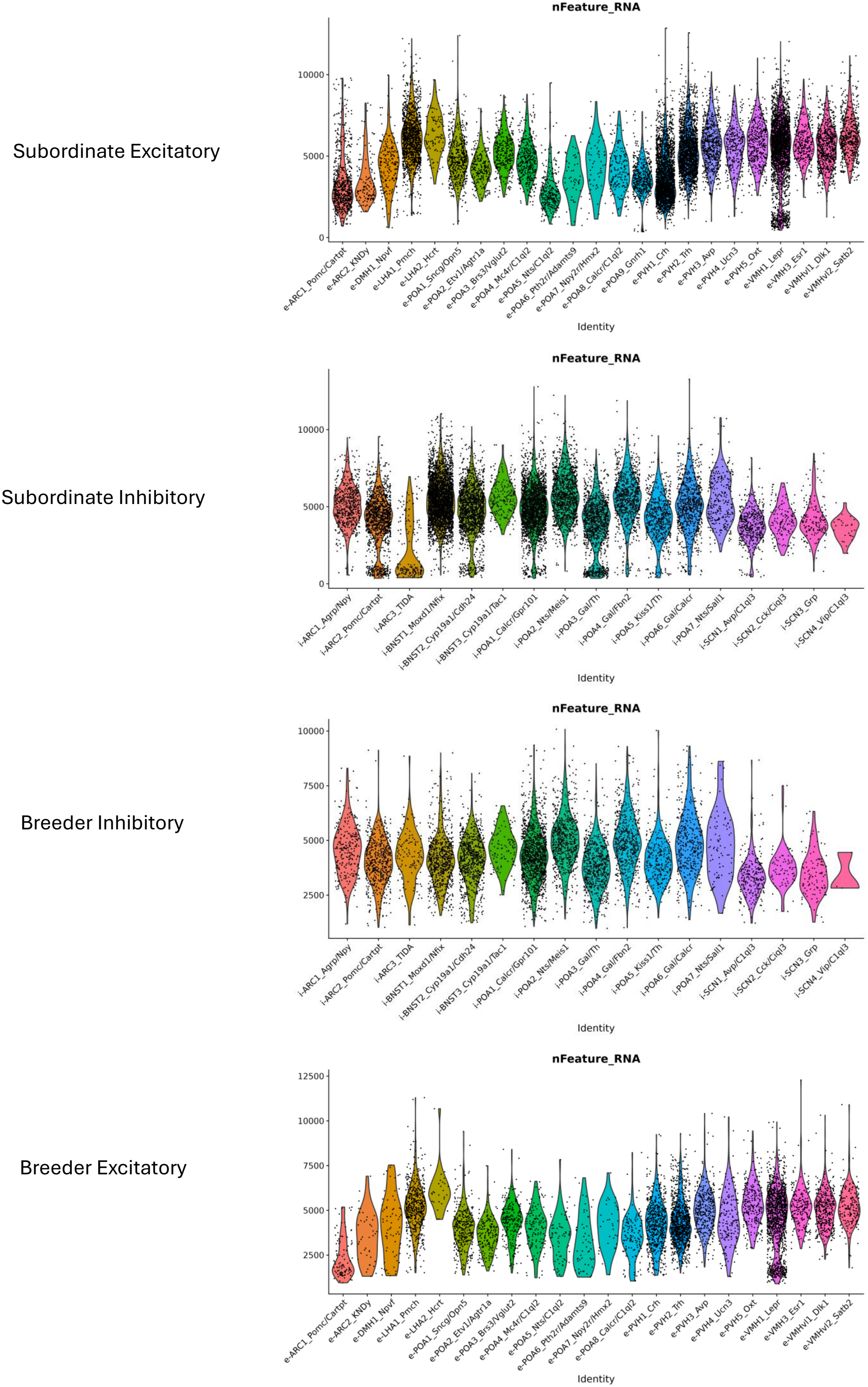
– Genes per cell by functionally annotated cell type.

**S4.**
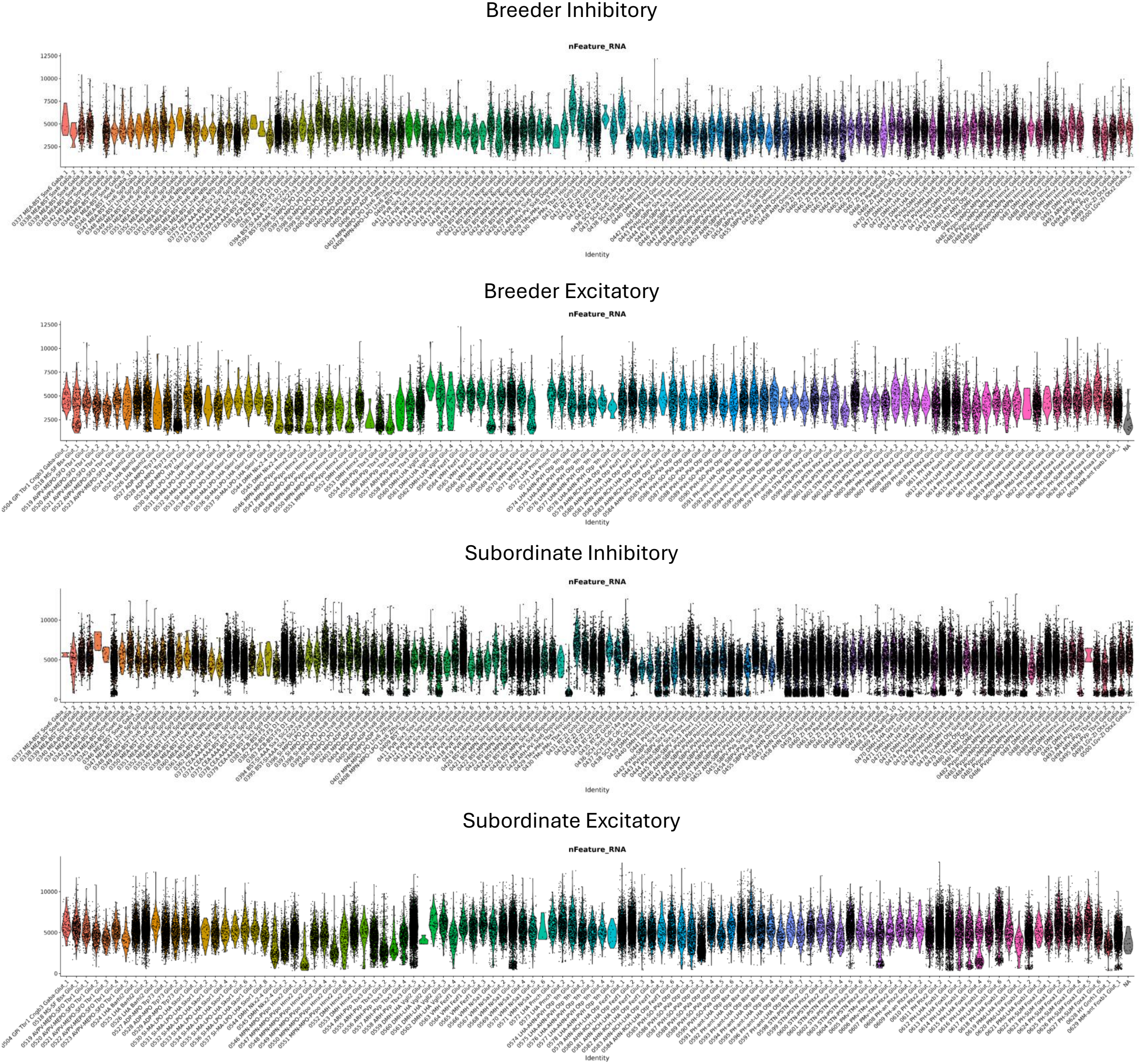
– Genes per cell by supertype.

**S5.**
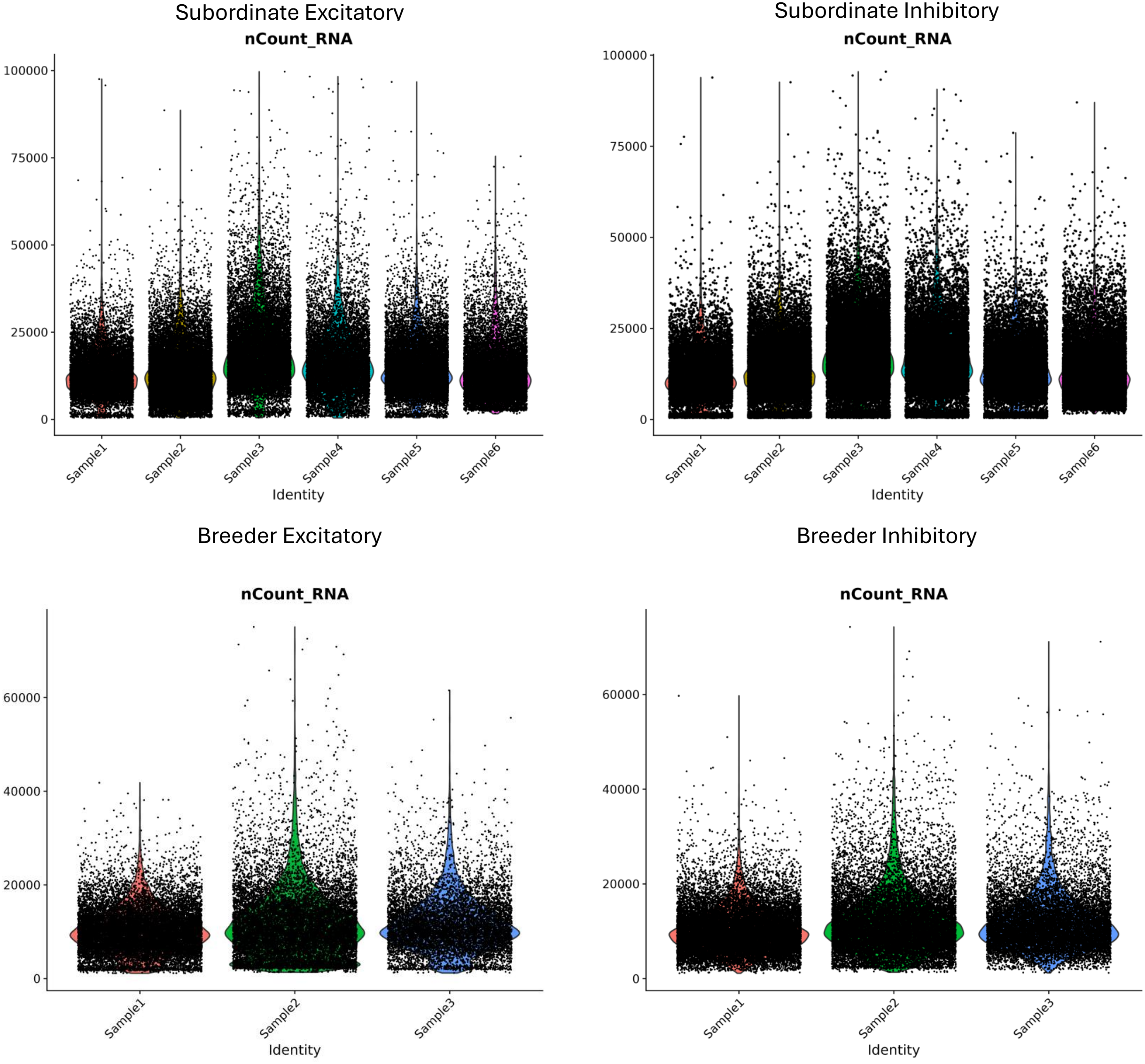
– UMIs by sample.

**S6.**
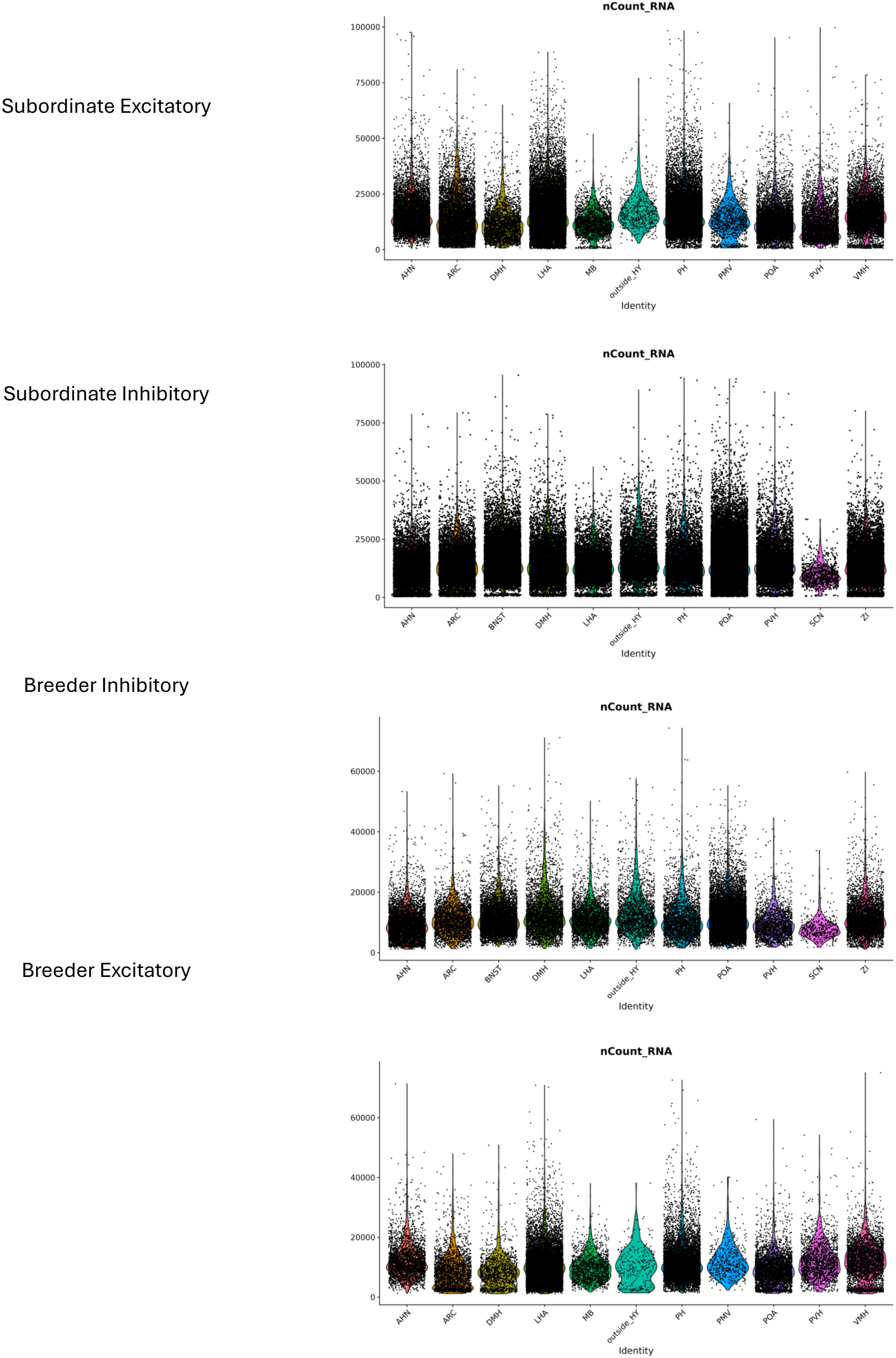
– UMIs by region.

**S7.**
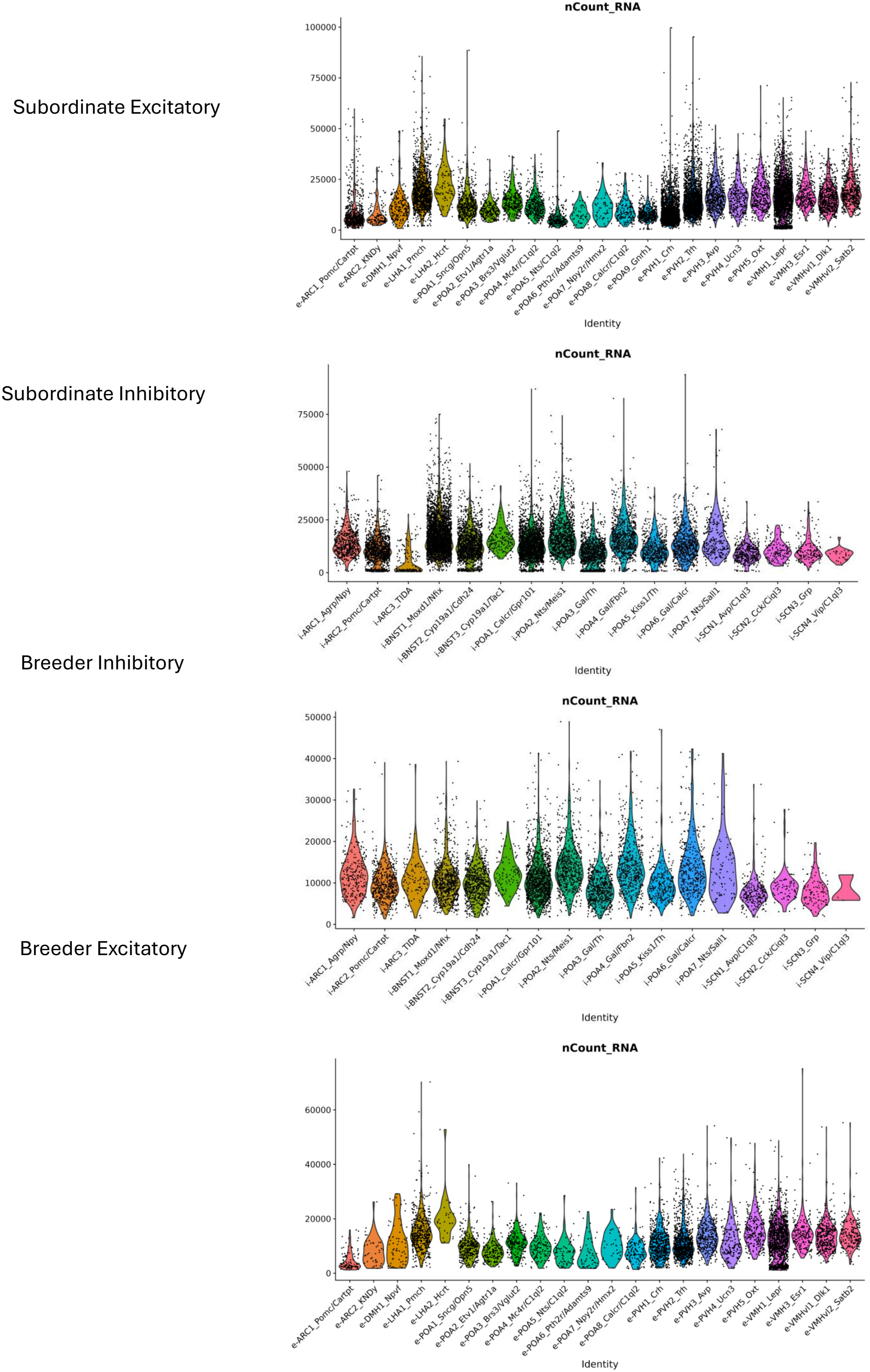
– UMIs by functionally annotated cell type.

**S8.**
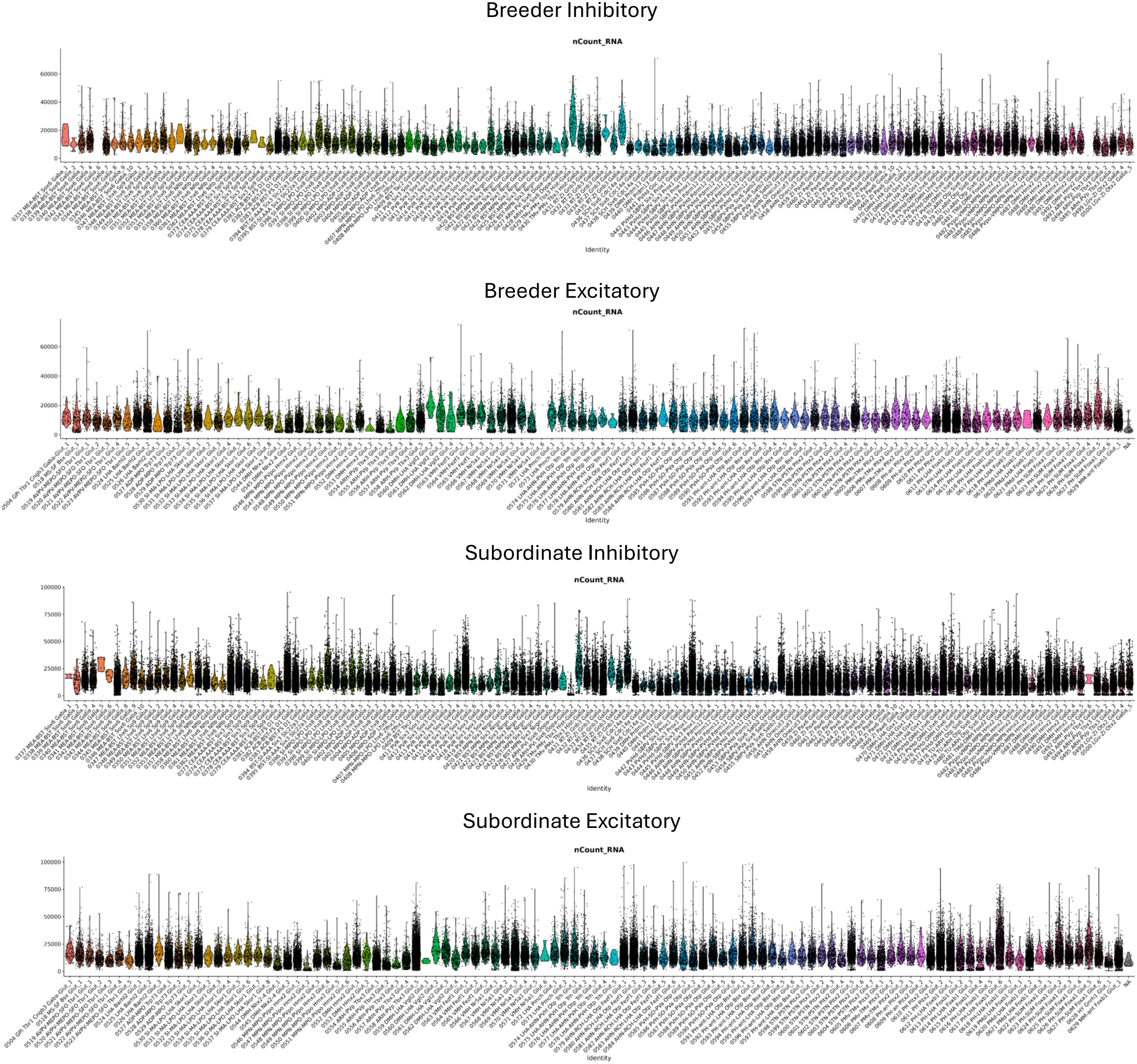
– UMIs by supertype.

**S9.**
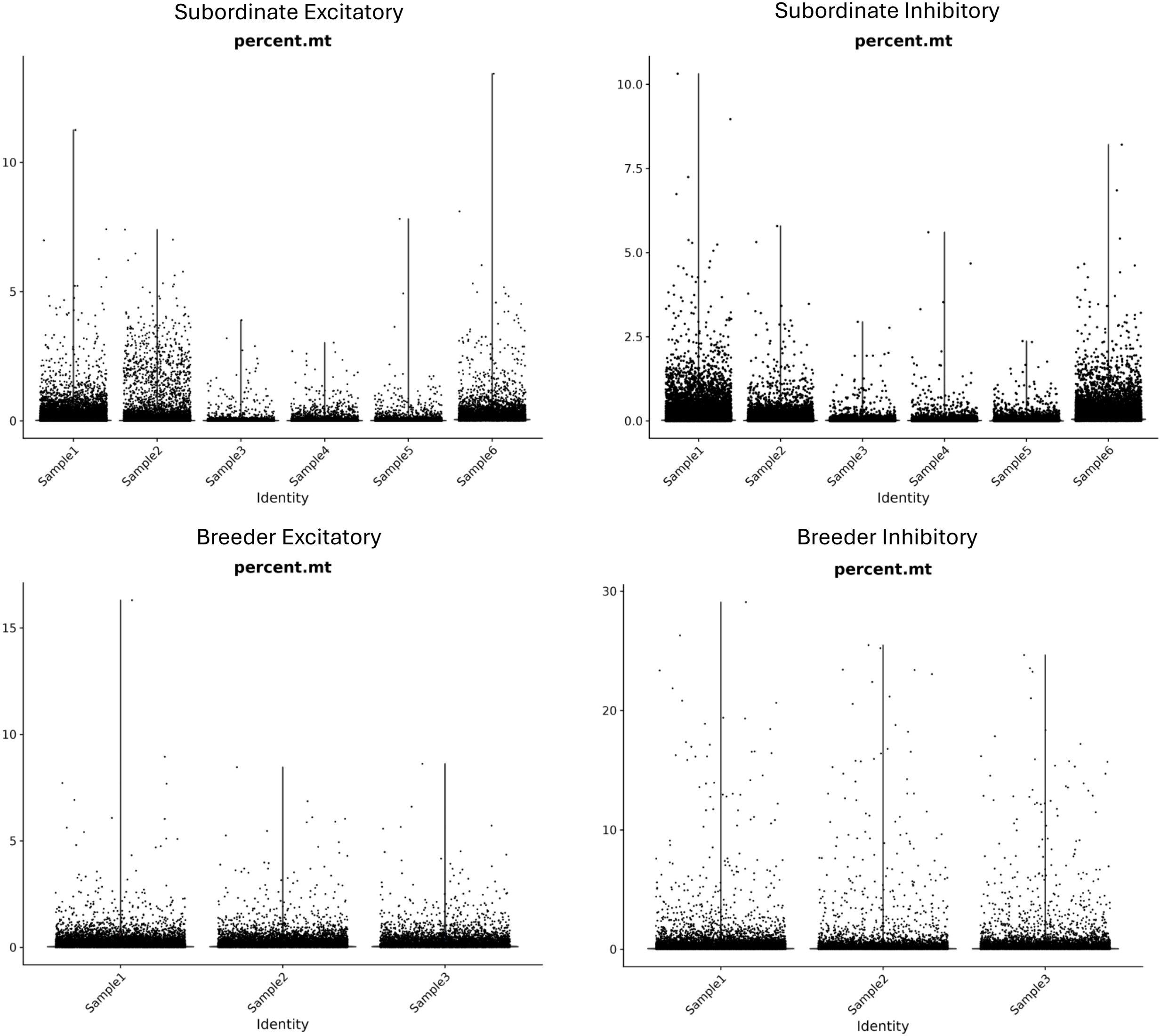
– Percent mitochondrial reads by sample.

**S10.**
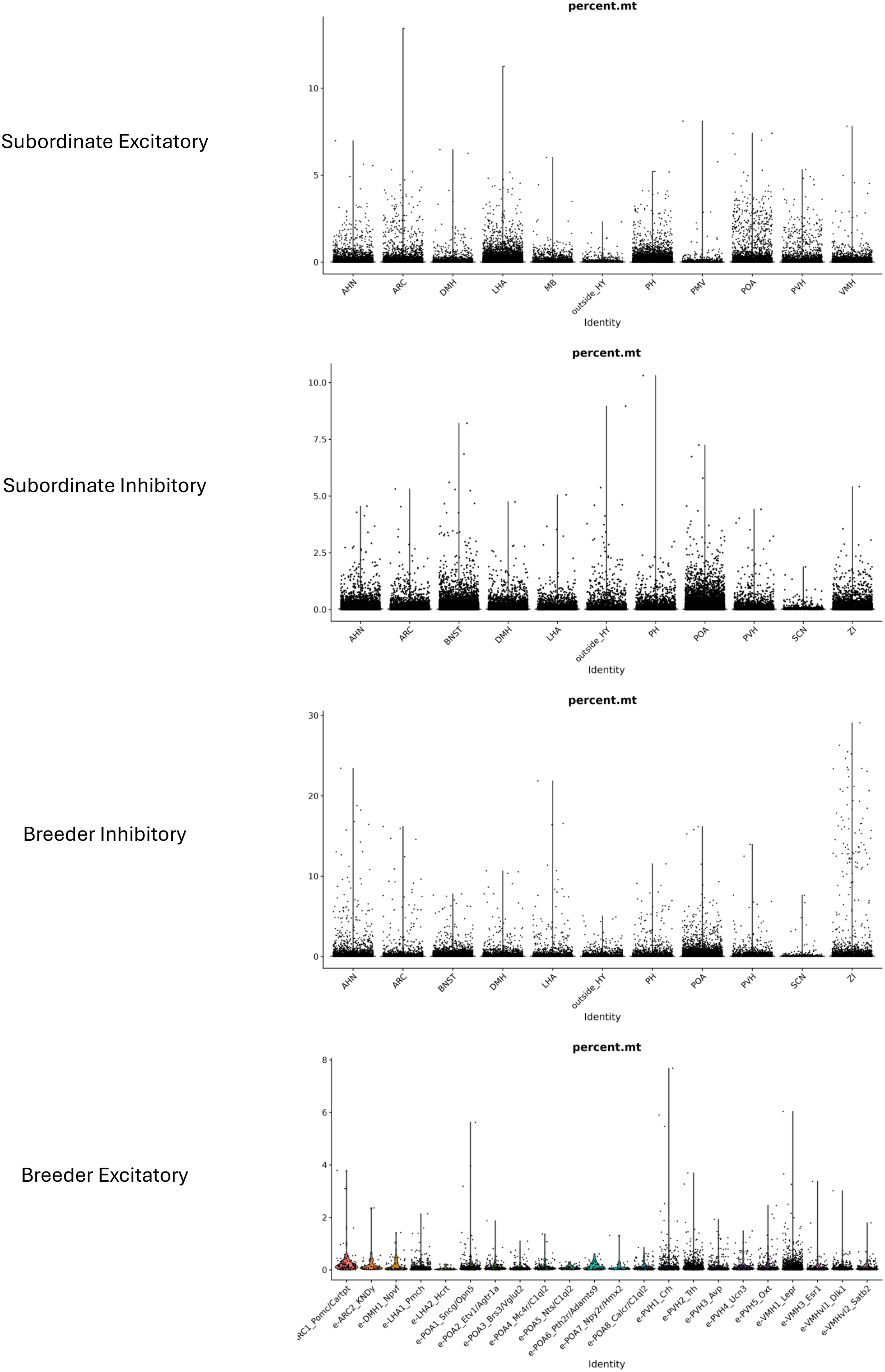
– Percent mitochondrial reads by region.

**S11.**
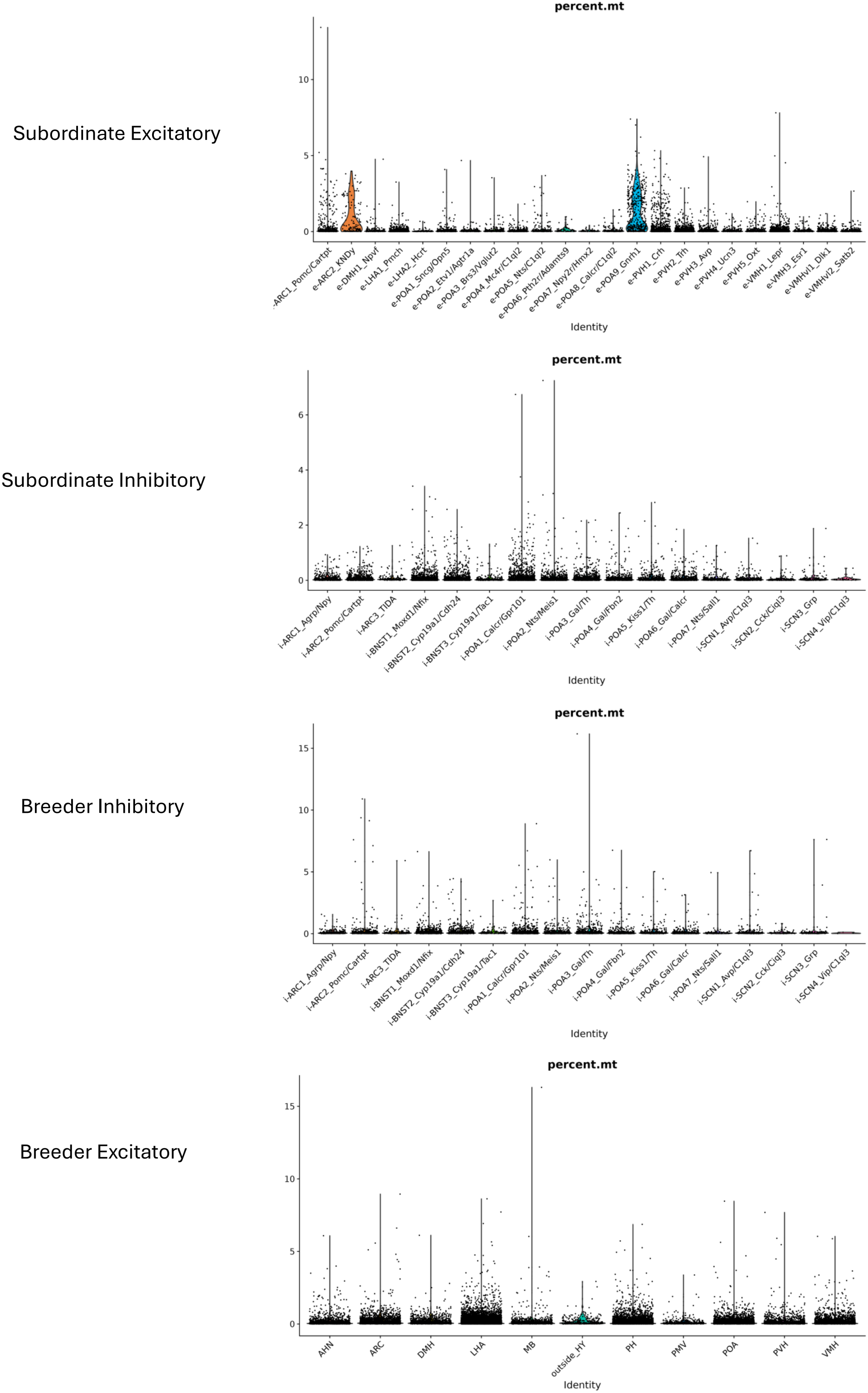
– Percent mitochondrial reads by functionally annotated cell type.

**S12.**
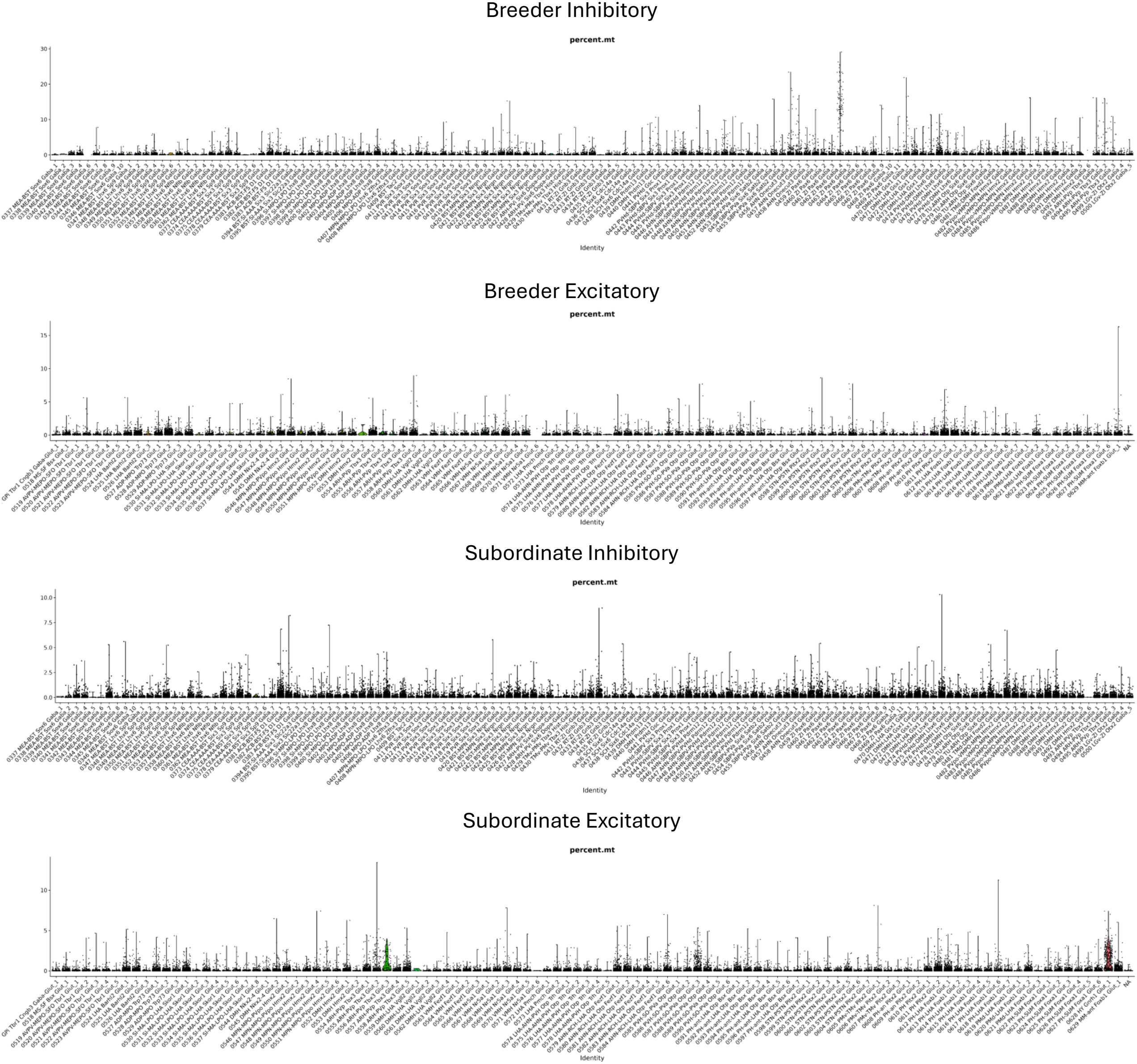
– Percent mitochondrial reads by supertype.

**S13.**
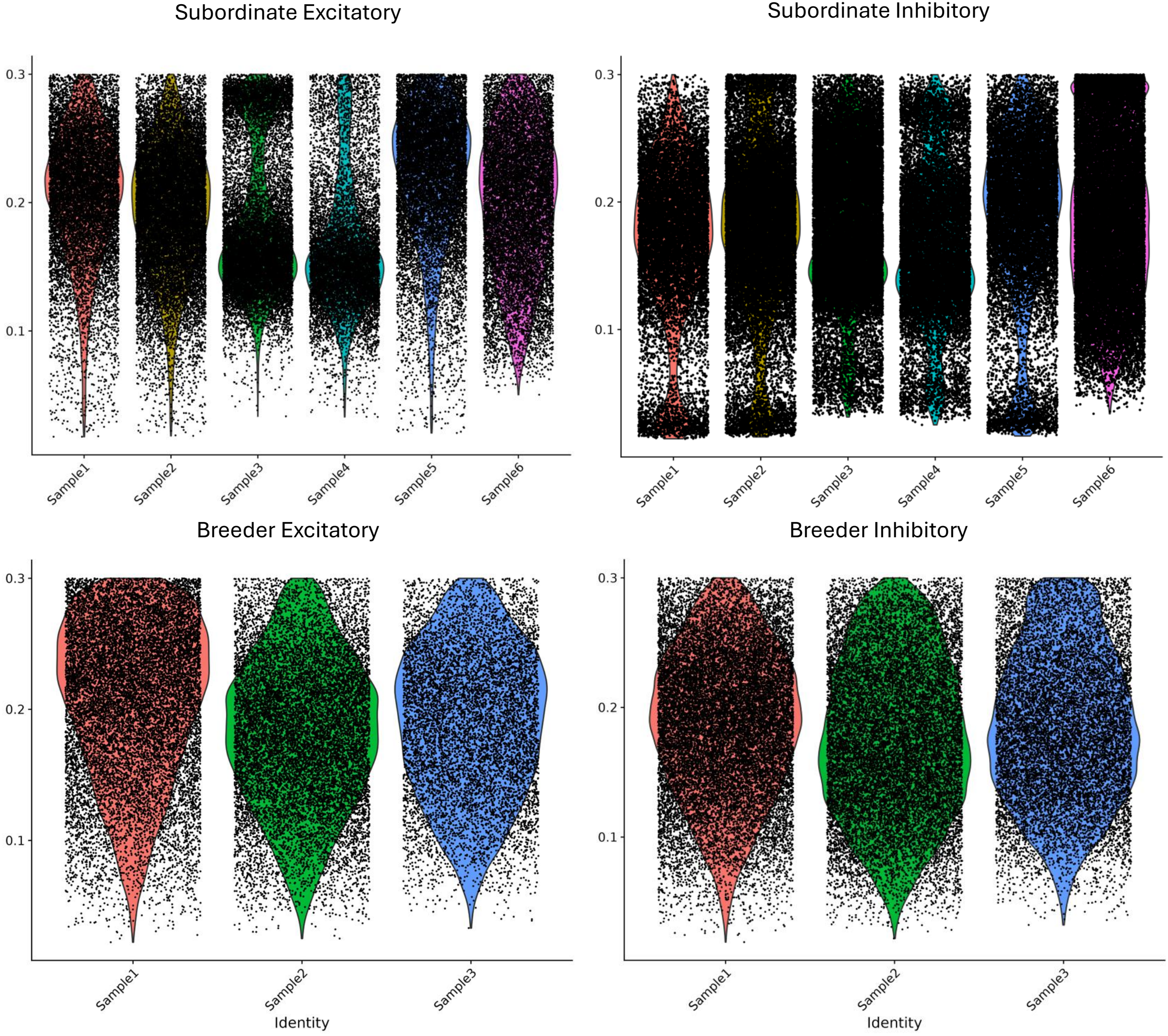
– Doublet scores by sample.

**S14.**
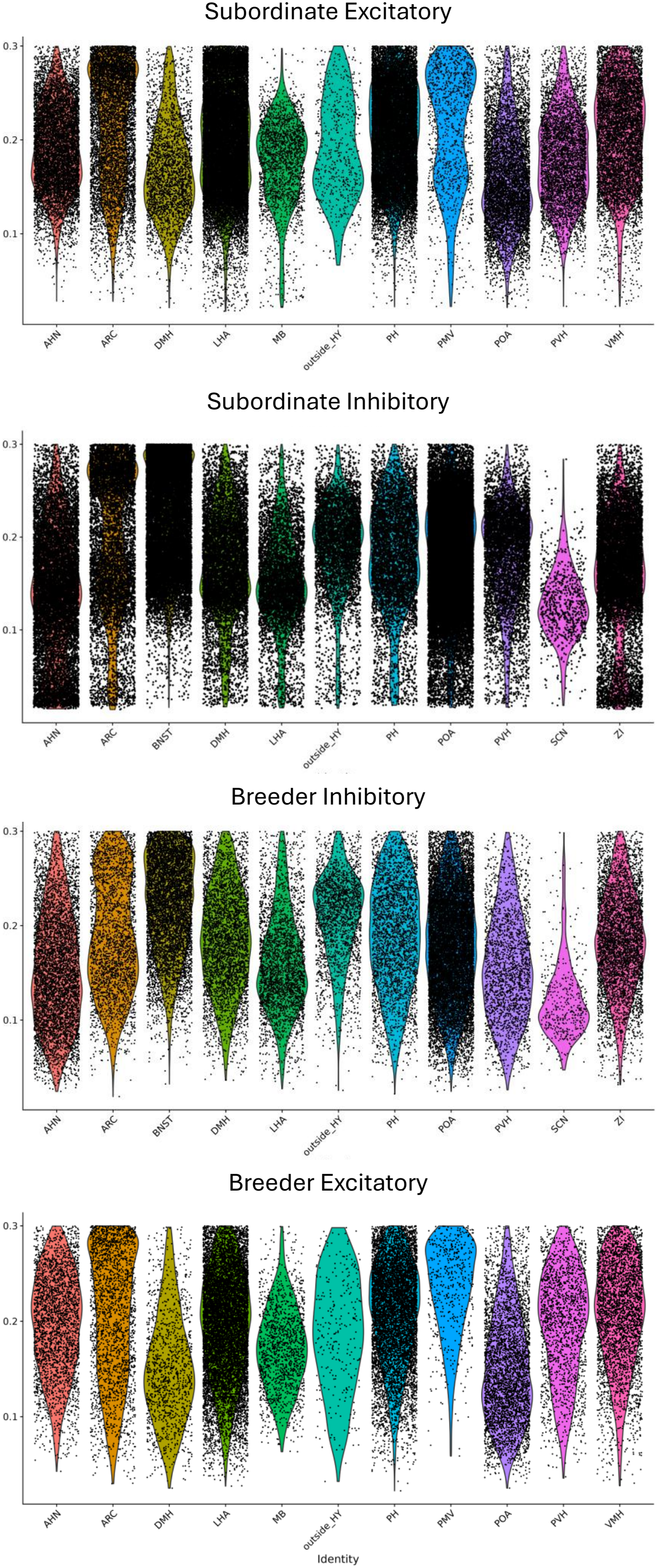
– Doublet scores by region.

**S15.**
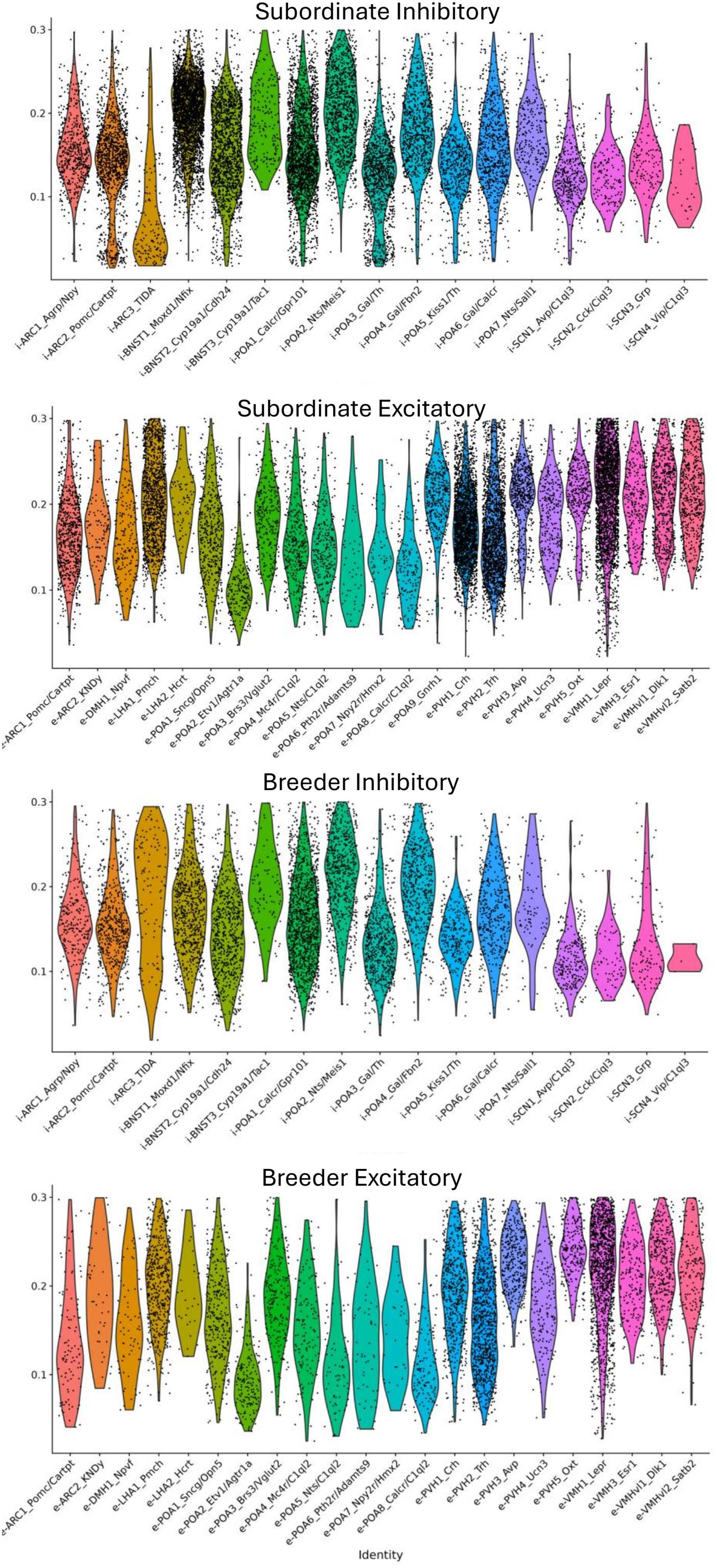
– Doublet scores by functionally annotated cell type.

**S16.**
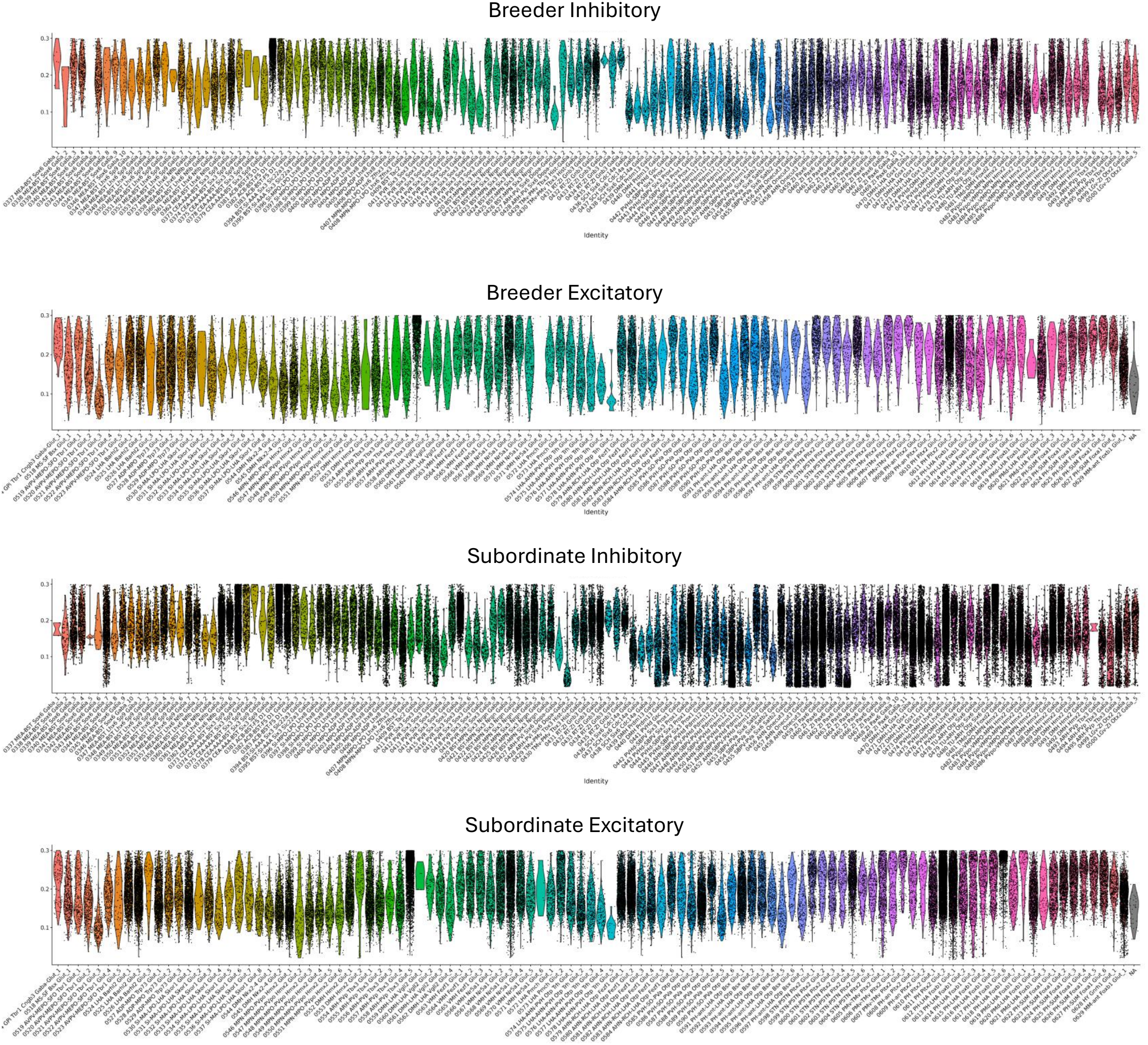
– Doublet scores by supertype.

**S17.**
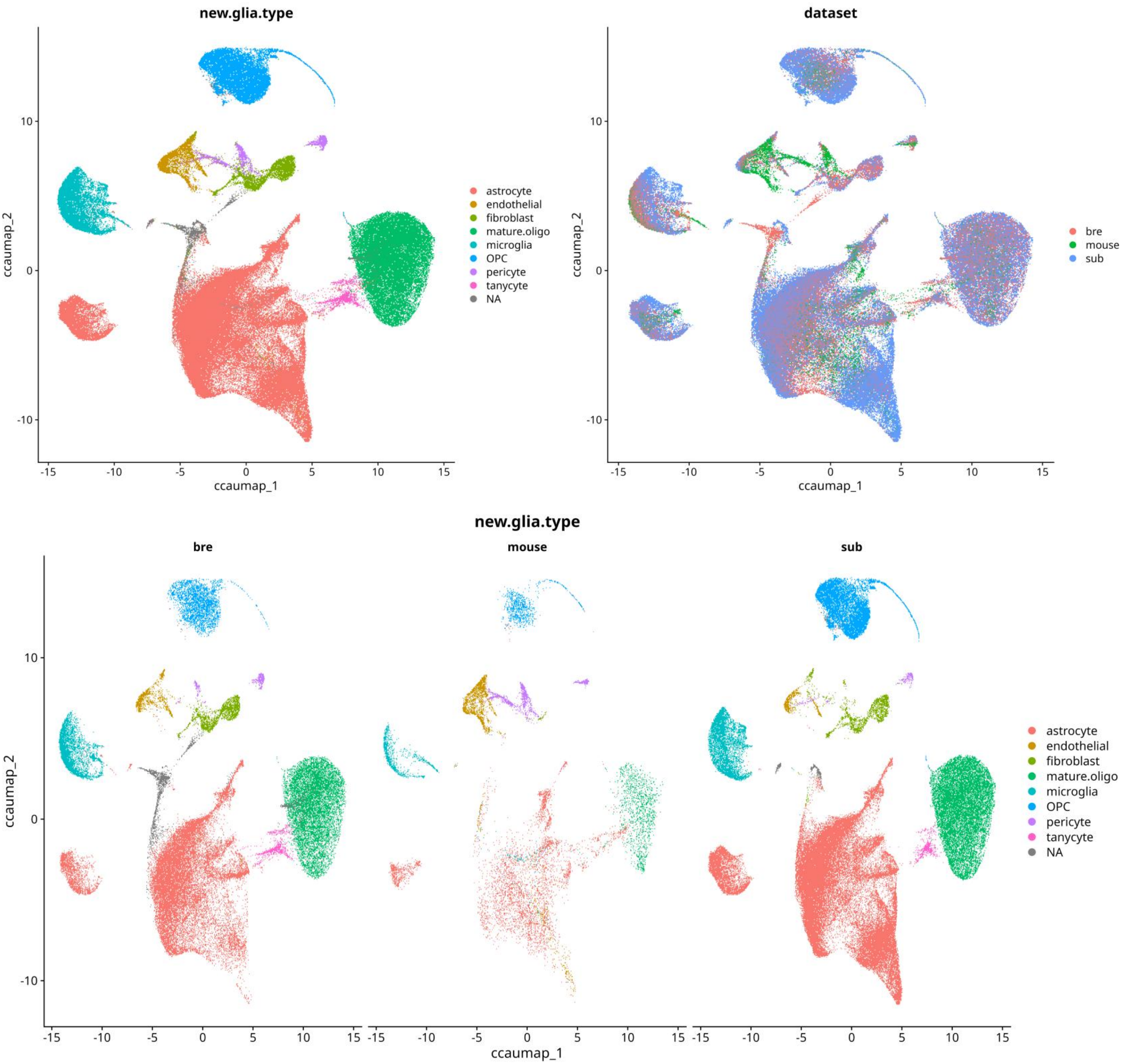
– Integrated glia UMAPs across datasets.

**S18.**
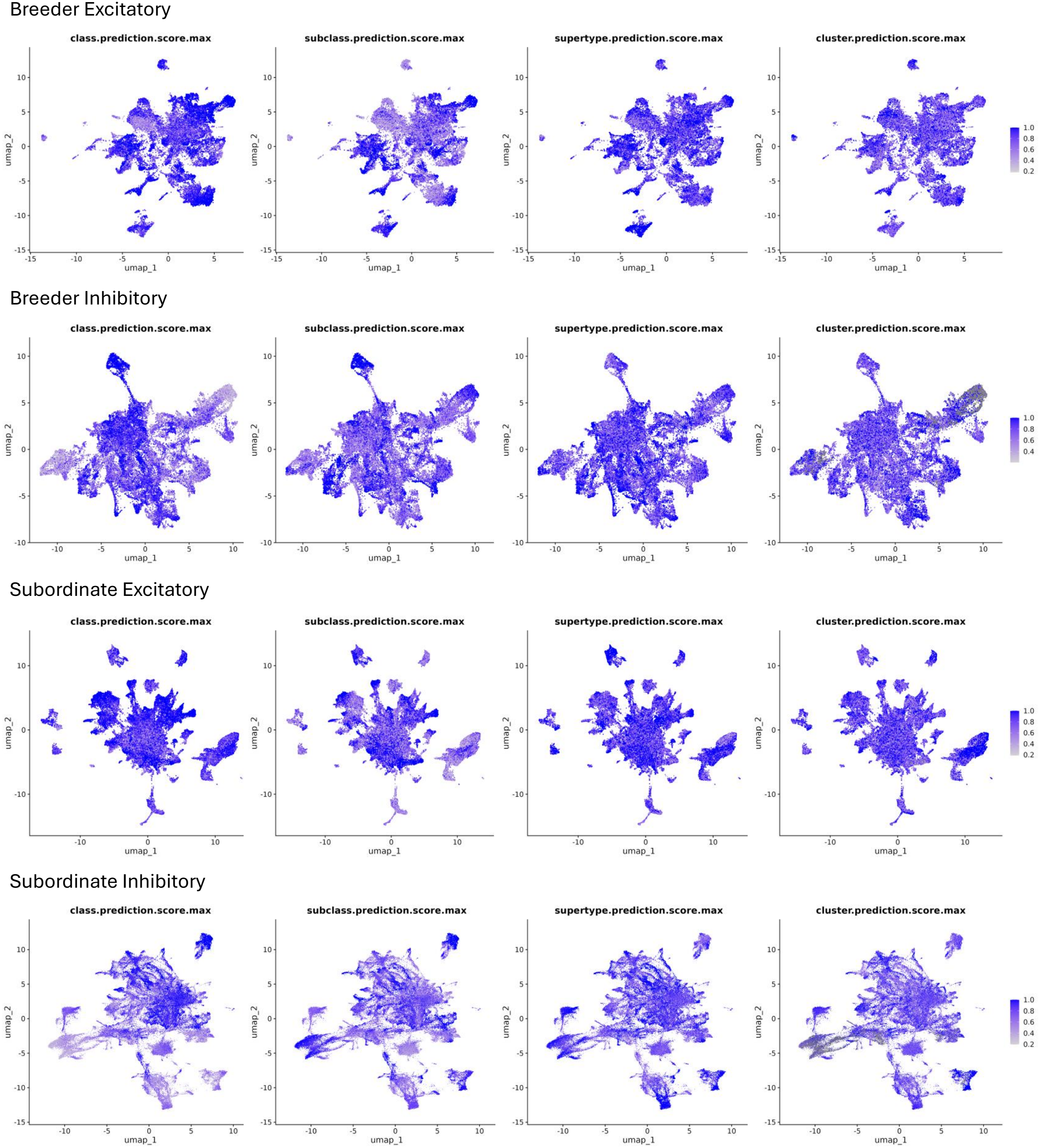
– UMAPs of prediction score for each label transfer level.

**S19.**
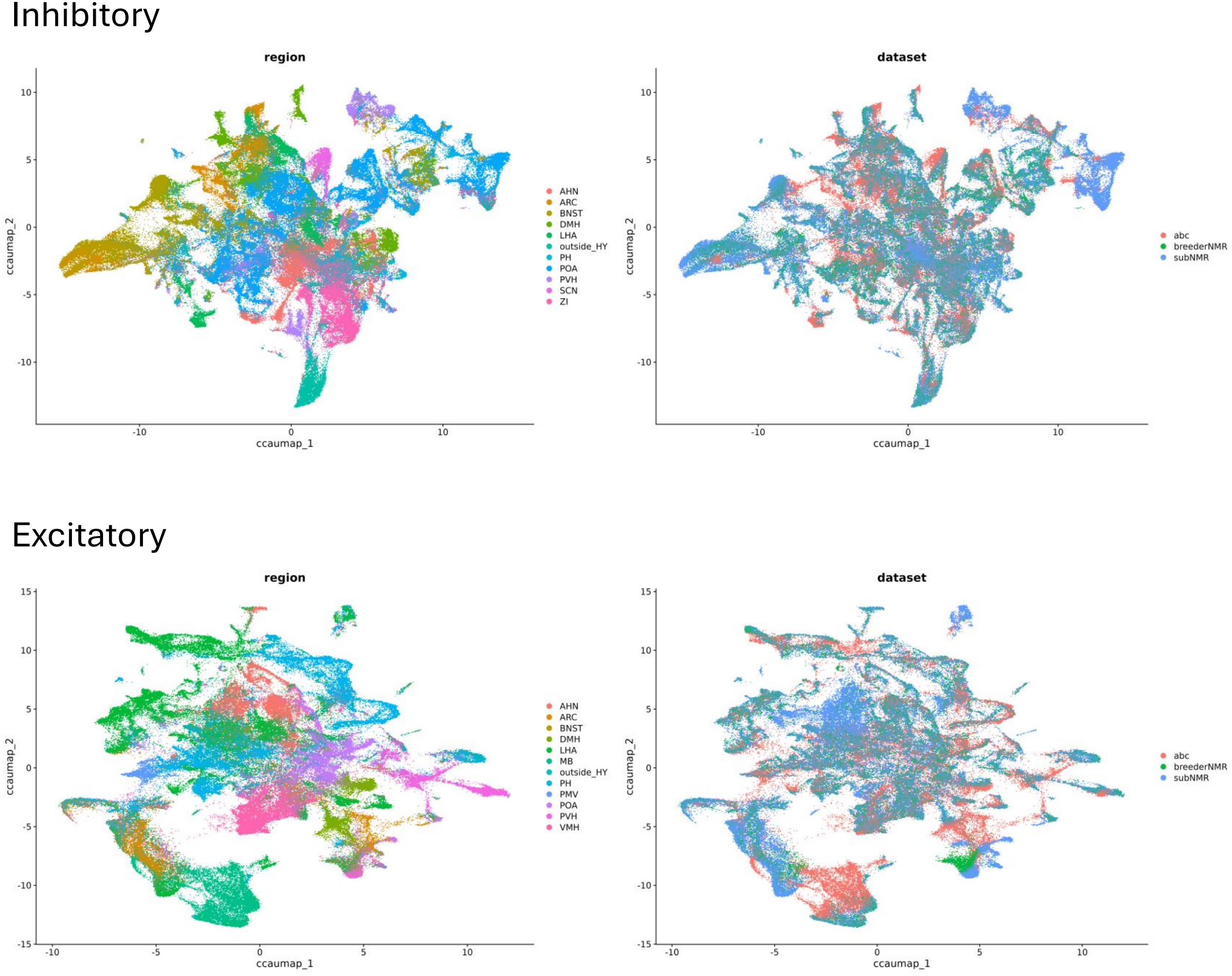
– Integrated neuronal UMAPs colored by region.

**S20.**
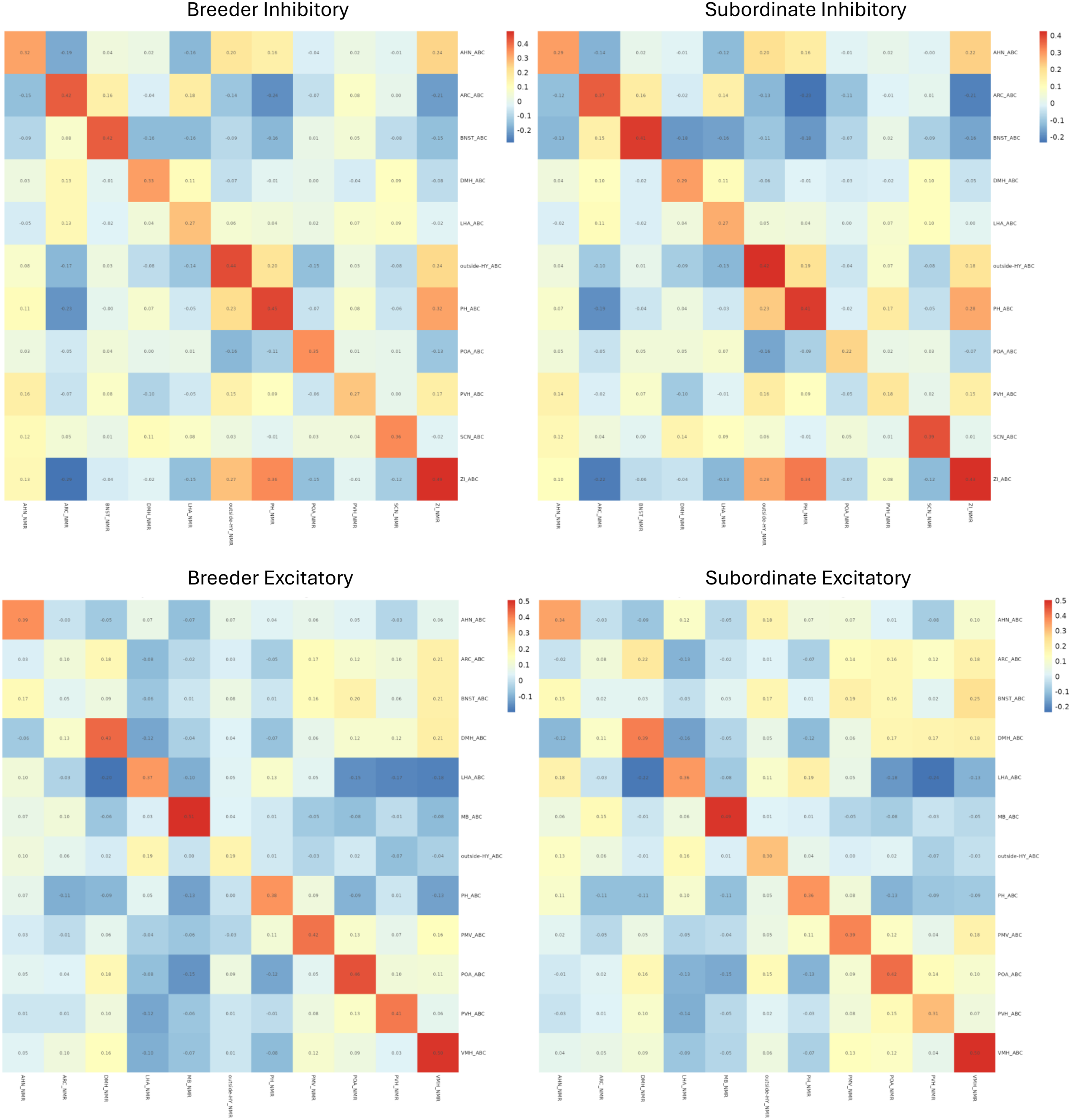
– Quantitative heatmaps of raw spearman correlation coefficients between mouse and NMR regions.

**S21.**
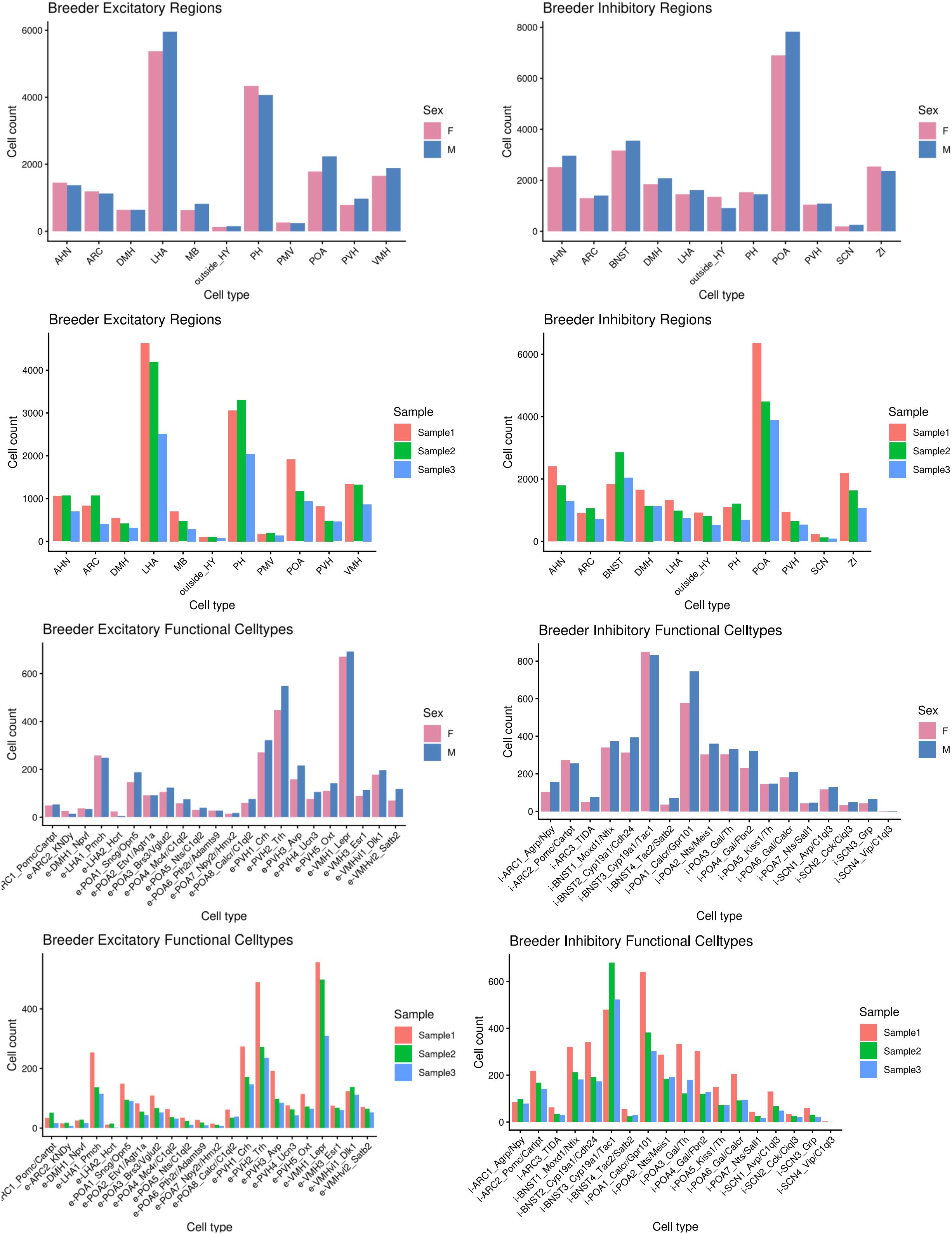
– Number of cells per sex and sample by region and functionally annotated cell type in breeder dataset.

**S22.**
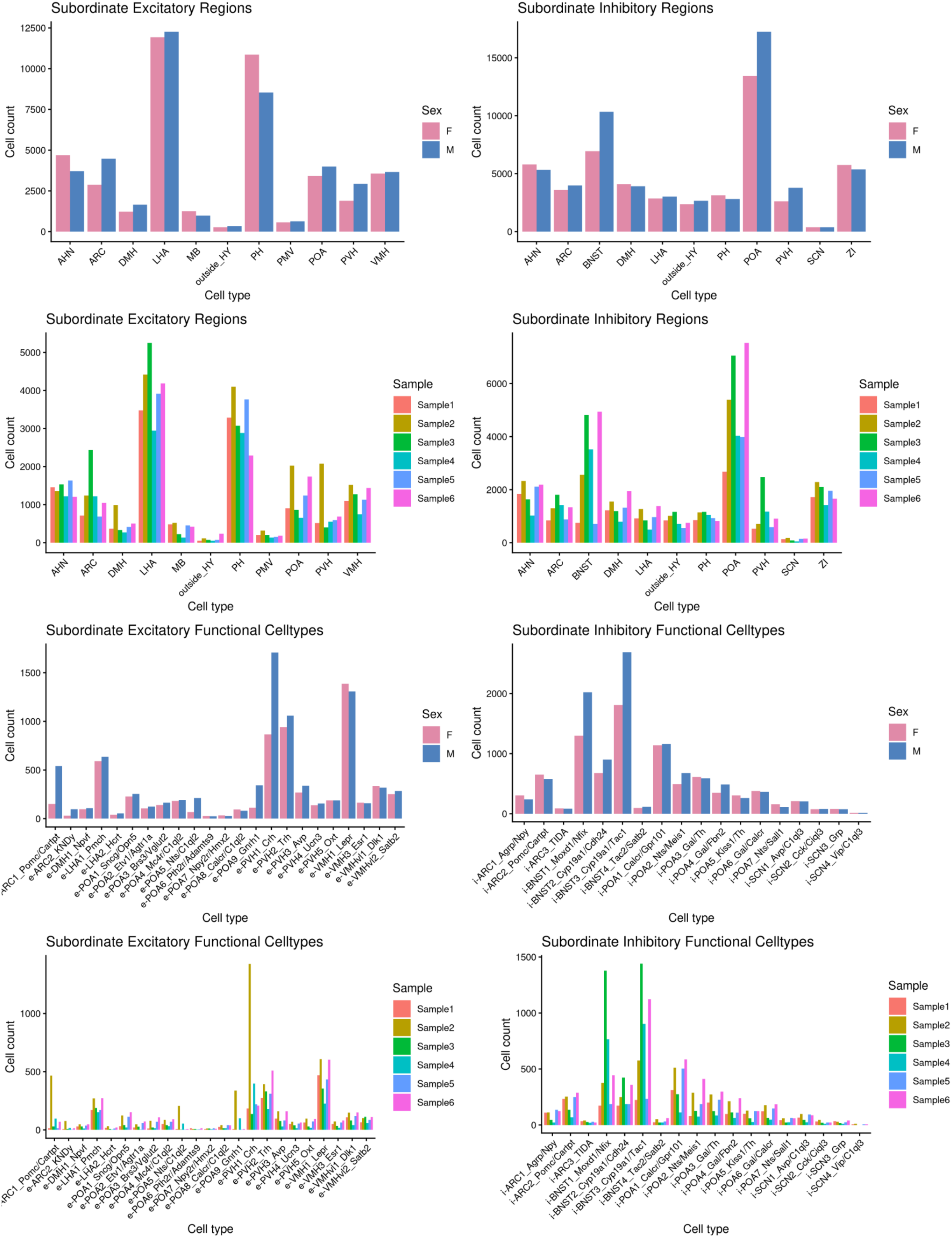
- Number of cells per sex and sample by region and functionally annotated cell type in adult subordinate dataset.

**S23.**
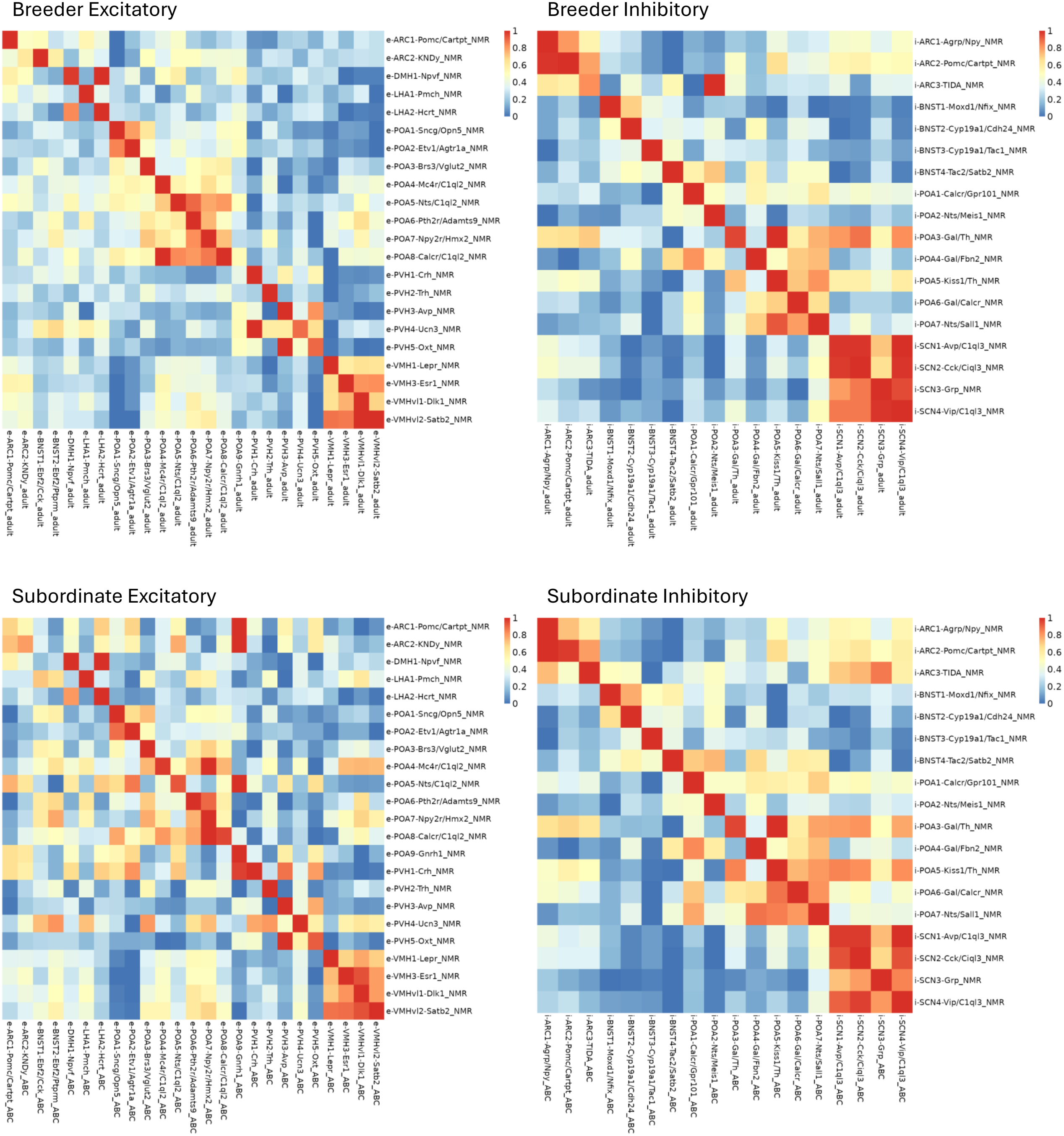
– Spearman correlation coefficients between mouse and NMR functionally annotated cell types, row normalized.

**S24.**
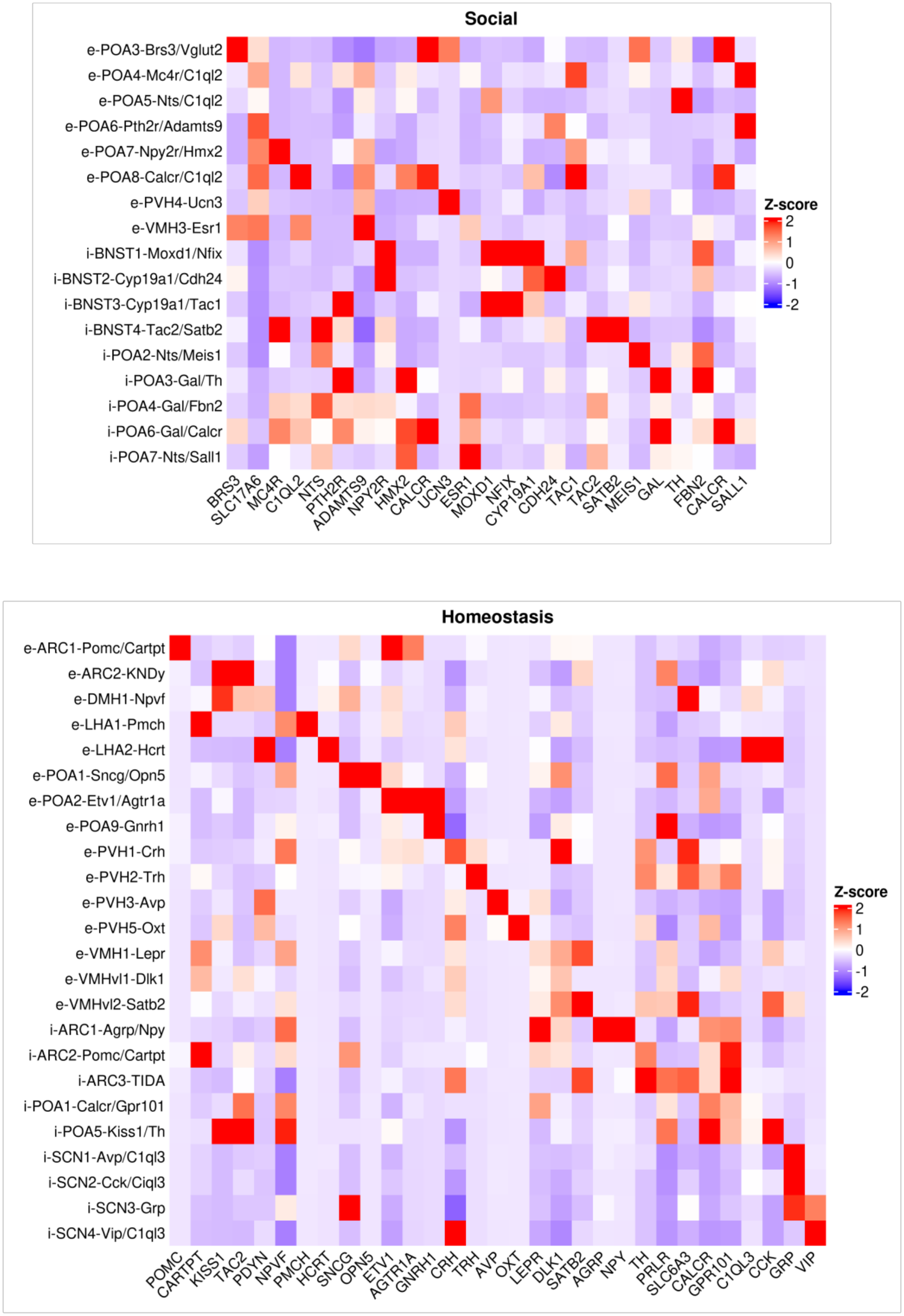
– Z-scored logCPM of murine canonical cell type markers in social and homeostasic functionally annotated cell types.

**S25.**
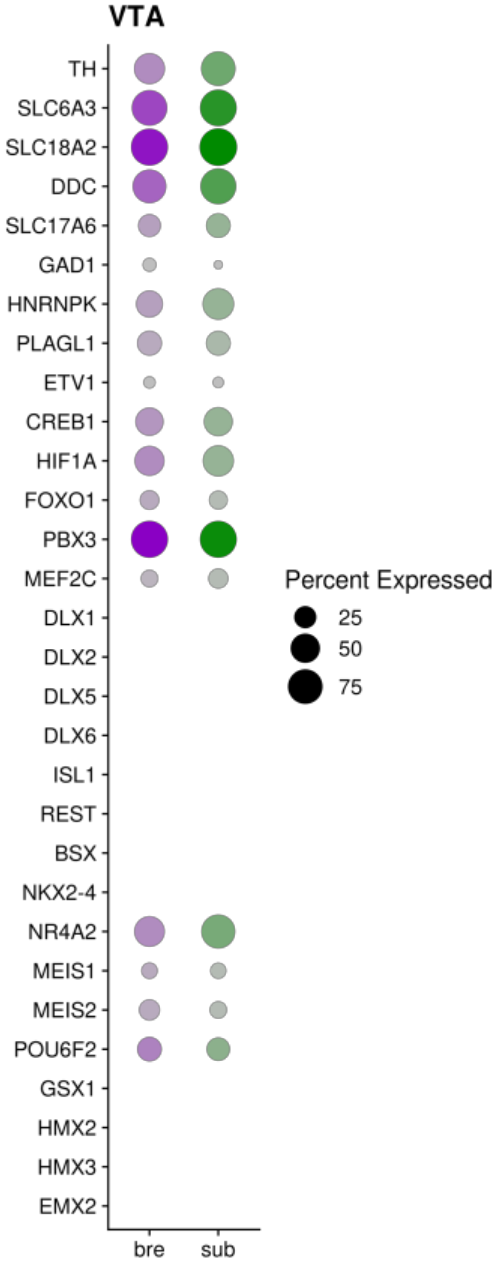
– Expression of TH-related transcription factors in NMRs

**S26.**
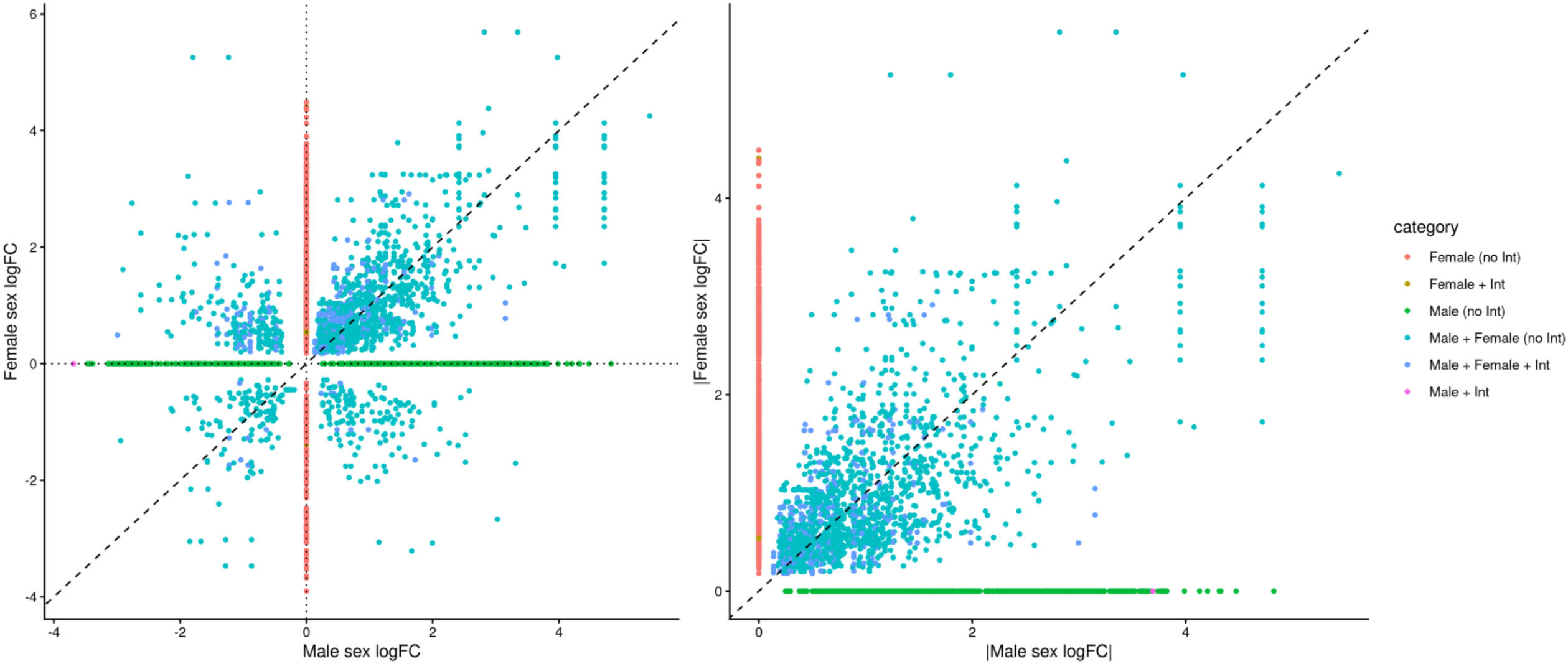
–Comparison of statusDEGs versus sex-status interaction DEGs as a function of logFC. “Sex + int” indicates genes that are differentially expressed both as a statusDEG and a sex-status interaction DEG. “Sex (no int)” indicate genes that are statusDEGs in a sex but not sex-status interaction DEGs. “Int” indicates genes that are sex-status interaction DEGs but not sexDEGs.

**S27.**
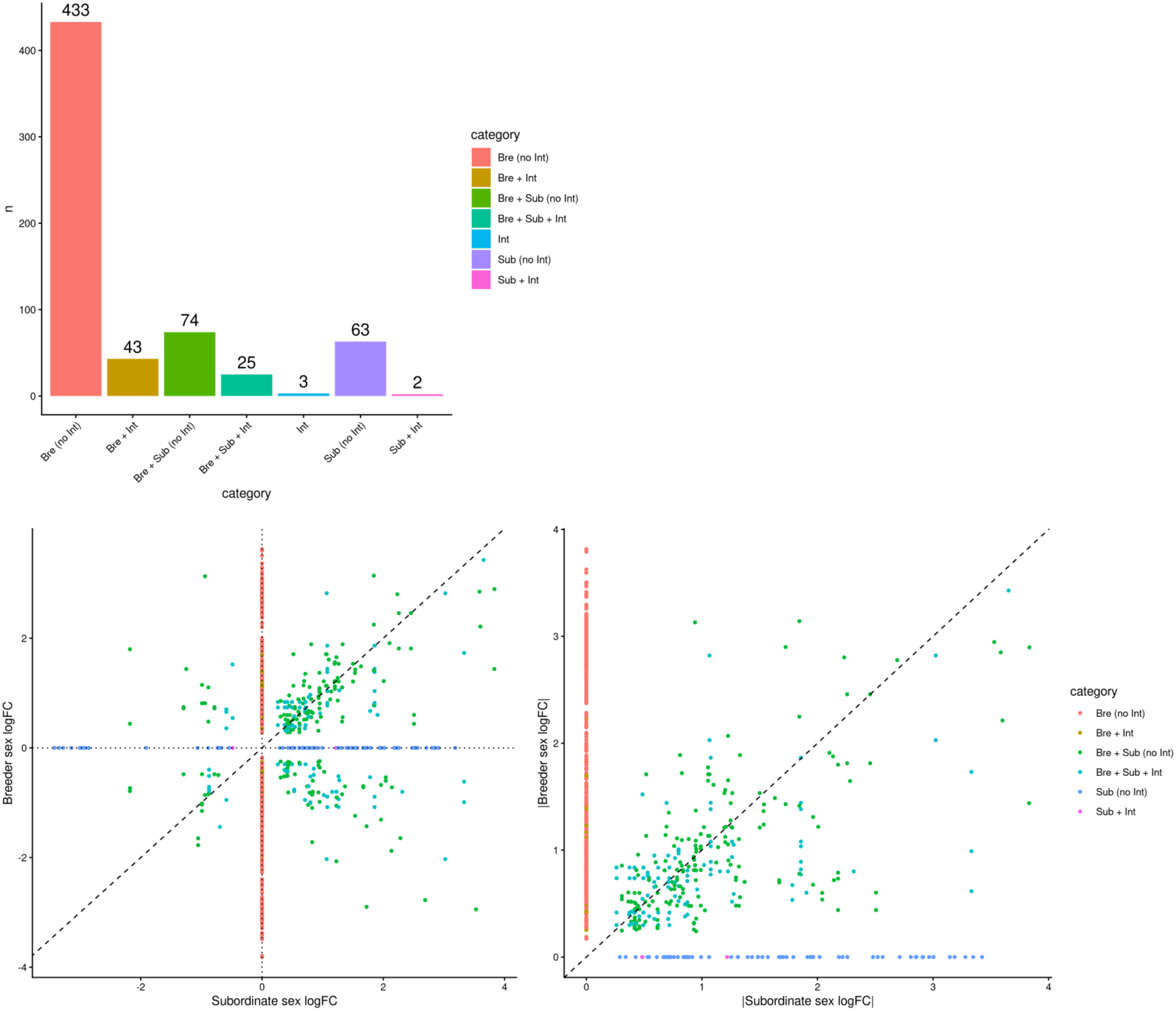
- Comparison of sexDEGs versus sex-status interaction DEGs. “Status + int” indicates genes that are differentially expressed both as a sexDEG and a sex-status interaction DEG. “Status (no int)” indicate genes that are sexDEGs in a sex but not sex-status interaction DEGs. “Int” indicates genes that are sex-status interaction DEGs but not sexDEGs. Number of genes in each category (top) and genes plotted by logFC in both statuses (bottom).

**S28.**
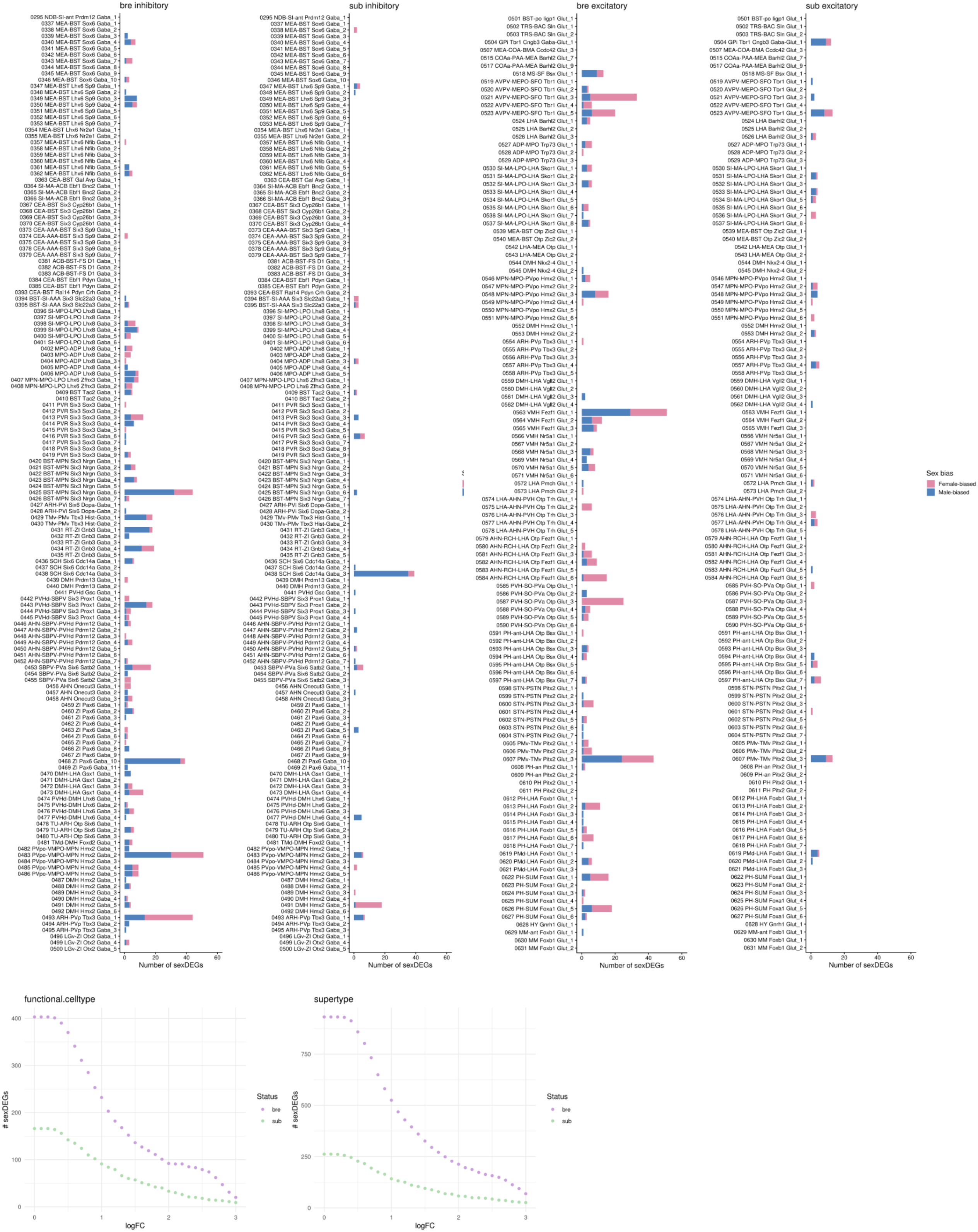
- sexDEGs in breeder and subordinate supertypes (top); number of sexDEGs as a function of logFC threshold in each status in functionally annotated cell types and supertypes (bottom).

**S29.**
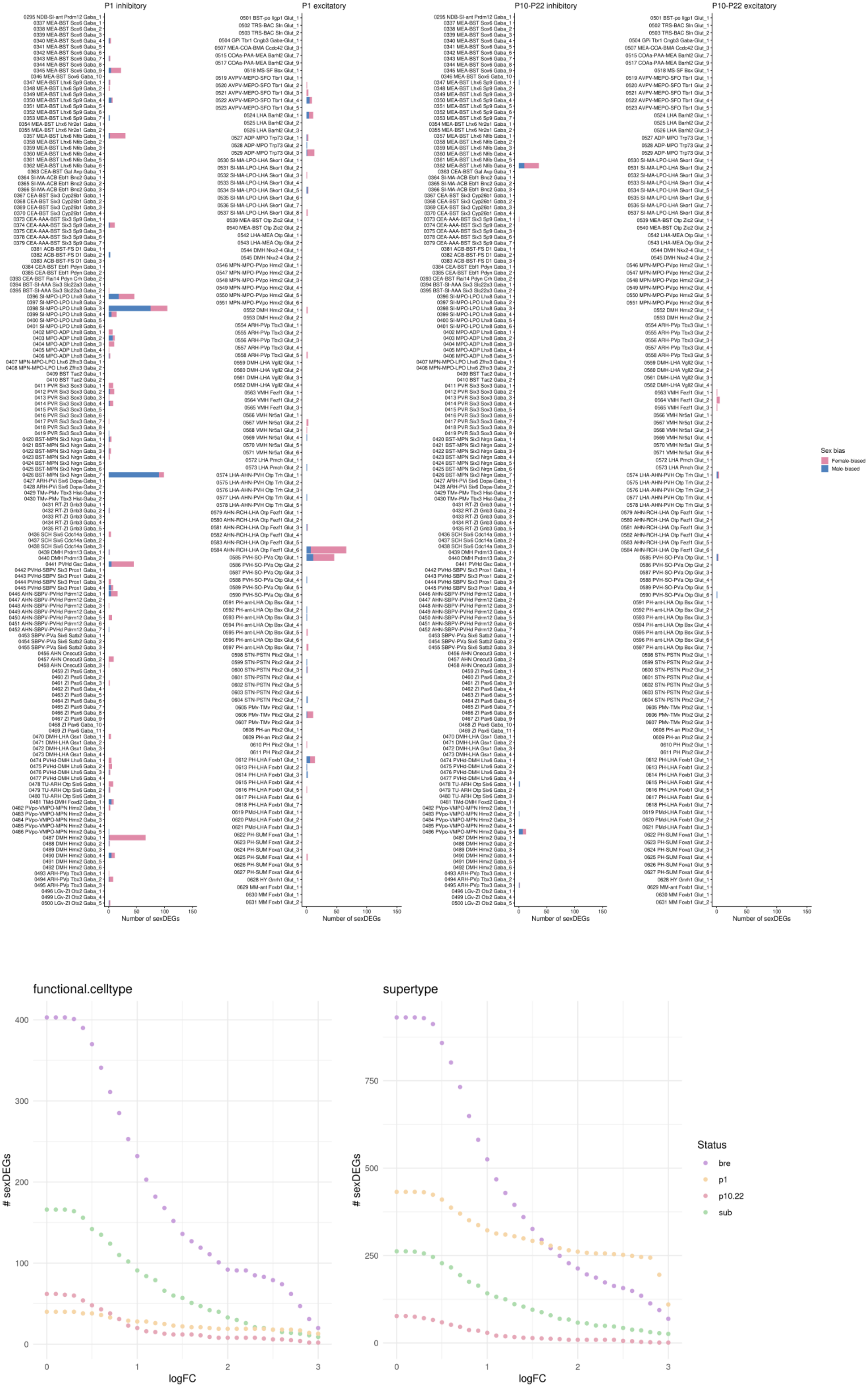
- sexDEGs in P1 and P10-P22 supertypes (top); number of sexDEGs as a function of logFC threshold in each status in functionally annotated cell types and supertypes (bottom).

**S30.**
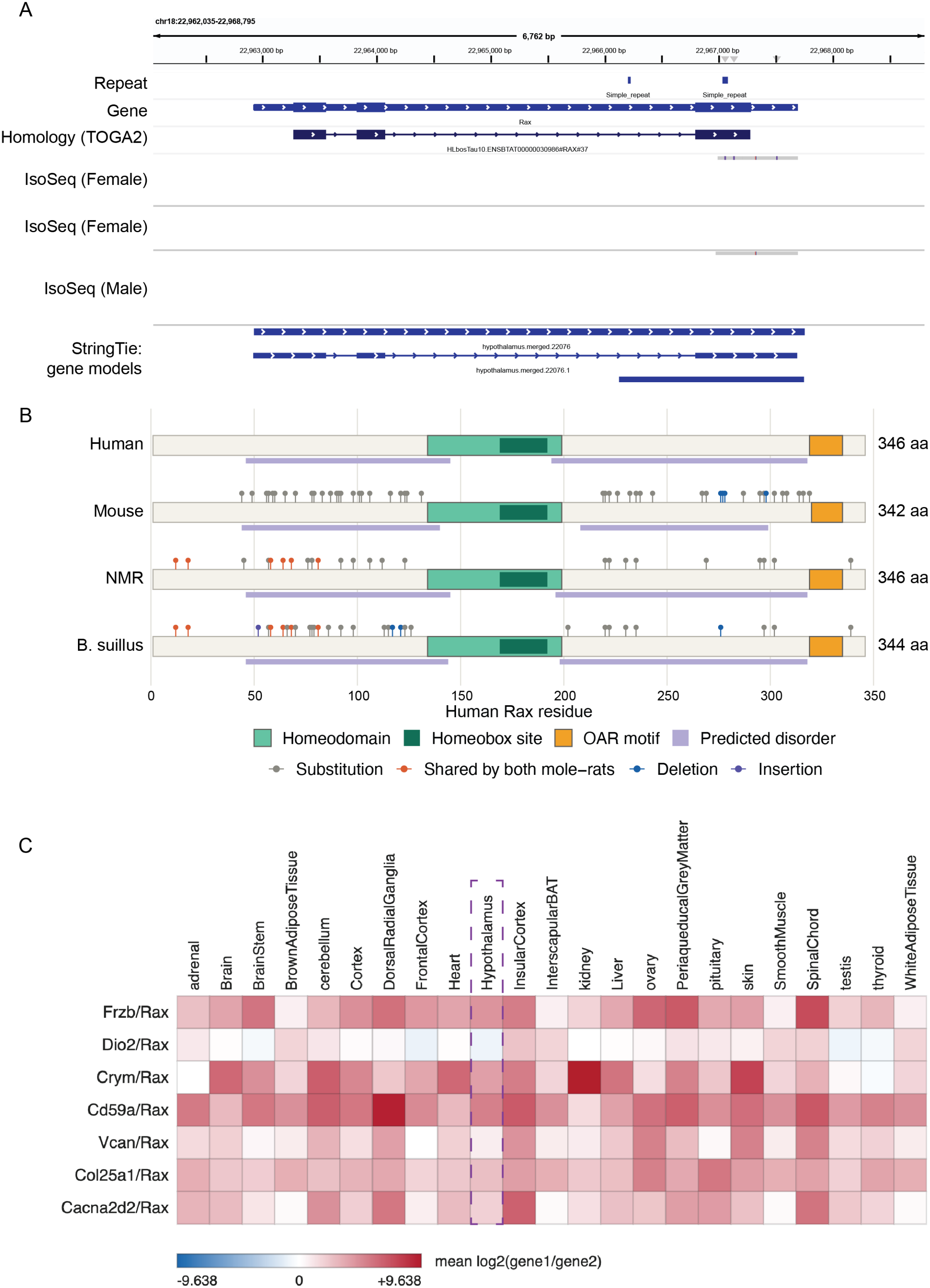
- Summary of *Rax* gene structure and regulation in the naked mole-rat (NMR). A) Interactive genome viewer of the NMR *Rax* gene. Each row shows the repeat content, *Rax* gene model, detection of *Rax* transcripts in two female and one male bulk hypothalamus Iso-seq sample, and the *Rax* gene model generated by short read RNA-seq in the combined bulk mouse hypothalamus. B) Multiple sequence alignment of the RAX protein in the human, mouse, NMR, and solitary, short lived, vision impaired African mole-rat, *Bathyergus suillus* (*B.sui*). Domains are annotated using the results of Interproscan with default parameters. Grey lollipops represent amino acid changes that are species specific, red lollipops represent shared substitutions between the NMR and *B.sui*, and blue and purple lollipops represent 1-3bp indels. C), Relative Rax length-normalized gene expression across several tissues from publicly available NMR bulk RNA-seq data from Bens et al. 2018 and Sokolowski et al. 2026. Each cell represents the median ratio of log2(“tancycyte subtype gene” / *Rax*) expression per tissue.

